# Contact-dependent cyanobactericidal activity of *Chromobacterium rhizoryzae* UM16 against *Microcystis aeruginosa* revealed by comparative proteomics and electron microscopy

**DOI:** 10.64898/2026.12.15.774443

**Authors:** Seonah Jeong, Ga Seul Lee, So-Ra Ko, Hayoung Lee, Minjae Son, Yun-Kyoung Kwon, Jeong Hee Moon, Hee-Sik Kim, Chi-Yong Ahn

## Abstract

Harmful cyanobacterial blooms driven by *Microcystis aeruginosa* pose increasing threats to freshwater ecosystems and public health worldwide. Although biological control has emerged as a promising and sustainable mitigation strategy, the molecular mechanisms underlying contact-dependent algicidal bacteria remain largely uncharacterized. In this study, *Chromobacterium rhizoryzae* UM16, a potent cyanobactericidal bacterium, was isolated from the epiphytic microbiome of submerged macrophyte *Myriophyllum spicatum*. Co-culture assays demonstrated near-complete suppression of *M*. *aeruginosa* within 48 h, whereas no inhibitory activity was observed in treatments using cell-free filtrates, indicating a contact-dependent mode of attack. Scanning electron microscopy revealed pores on the surface of *M. aeruginosa* cells. Cryo-transmission electron microscopy further identified type VI secretion system, R-type tailocin-like structures, flagella, and pili in UM16. Comparative proteomic analyses during co-culture uncovered coordinated upregulation of proteins involved in chemotaxis, flagellar assembly, type VI secretion systems, tailocin-related proteins, and diverse hydrolytic enzymes, suggesting the deployment of a multifaceted contact-killing arsenal. Collectively, these findings indicate that *C. rhizoryzae* UM16 employs a sophisticated “search-and-destroy” strategy: chemotactic tracking followed by synergistic membrane-disrupting and enzymatic attacks on cyanobacterial cells. As an ecologically native freshwater bacterium exhibiting high target specificity, UM16 represents a promising candidate for the precise and sustainable control of harmful cyanobacterial blooms.

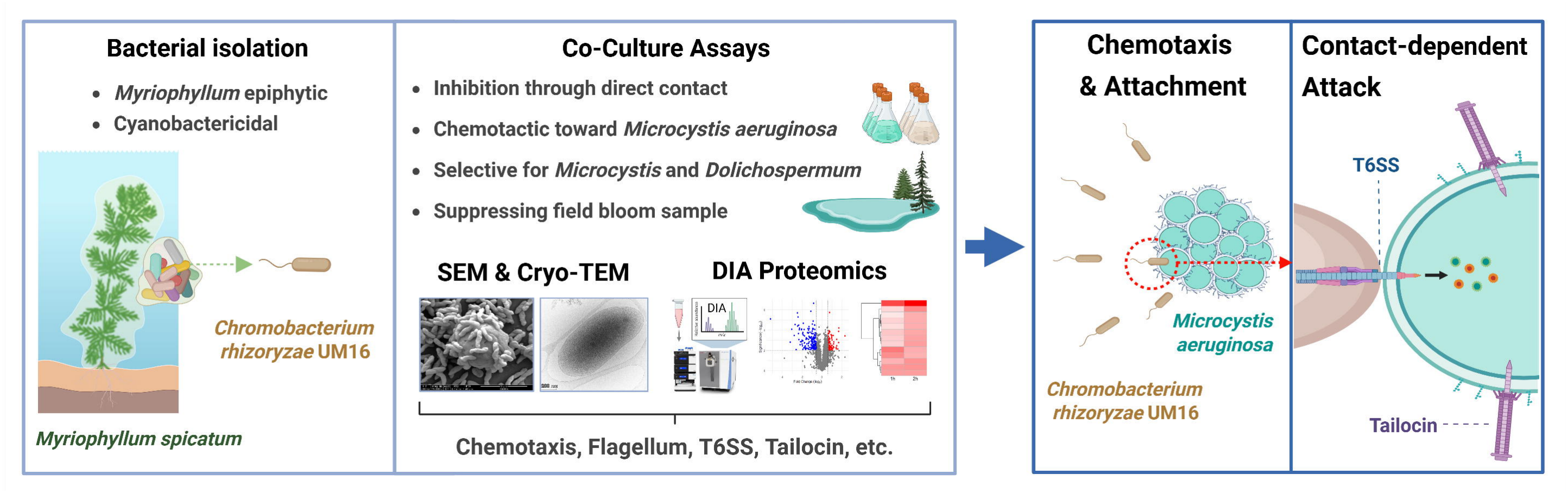

## 1. Introduction

Harmful cyanobacterial blooms in inland waters have increased globally in both frequency and intensity over recent decades, due to the combined effects of anthropogenic nutrient enrichment and climate change, posing serious threats to aquatic ecosystems, drinking water security, and public health (Feng et al., 2025; Qiu et al., 2025; Zhang et al., 2025). In particular, recurrent *Microcystis* blooms, characterized by prolonged bloom duration, increased dominance, and elevated toxin production under warming and eutrophic conditions, represent a major challenge to the sustainable management of safe freshwater resources (Feng et al., 2025; Savadova-Ratkus et al., 2025). Despite continued management efforts, conventional physical and chemical mitigation strategies remain insufficient for effective *Microcystis* bloom control. Physical approaches are often limited by high installation and operational costs as well as poor scalability, whereas chemical treatments entail substantial risks of secondary pollution through the generation of hazardous by-products and the non-selective disruption of aquatic ecosystems (Kibuye et al., 2021a; Kibuye et al., 2021b; Song et al., 2023).

Consequently, biological control has gained attention as an environmentally sustainable alternative with minimal collateral impacts. Various biological agents, including bacteria, fungi, phages, and zooplankton, have been investigated for the mitigation of cyanobacterial blooms (Aranda et al., 2023; Kang et al., 2024; Song et al., 2023). Among these, bacterial agents are considered particularly promising owing to their rapid proliferation, high efficacy, and target specificity (Coyne et al., 2022; Kim et al., 2024; Morón-López et al., 2024). Macrophytes also represent an important biological strategy, as numerous species produce allelopathic compounds that suppress cyanobacterial growth (Kang et al., 2024; Mohamed, 2017; Wang and Liu, 2023). Notably, *Myriophyllum spicatum* (Eurasian watermilfoil) has been widely reported to exert allelopathic effects on *Microcystis aeruginosa* (Mohamed, 2017; Gao et al., 2022; Jeong et al., 2021). Beyond these chemically mediated effects, the microbial communities associated with macrophytes are increasingly recognized as important regulators of water quality and cyanobacterial population dynamics (Gao et al., 2026; Wang et al., 2024; Wijewardene et al., 2022).

Cyanobactericidal bacteria exert their effects through either direct or indirect modes of action. Indirect mechanisms involve the secretion of secondary metabolites that induce target cell mortality, while direct mechanisms depend on cell-to-cell contact between bacterial and cyanobacterial cells (Coyne et al., 2022; Morón-López et al., 2024). In indirect-mode cyanobactericidal bacteria, the secreted algicidal compounds are structurally diverse, encompassing alkaloids, peptides, fatty acids, terpenes, enzymes, and various low-molecular-weight metabolites. These compounds target diverse cellular processes and structures in cyanobacterial cells, ultimately leading to growth inhibition or cell lysis (Coyne et al., 2022; Meyer et al., 2017).

In contrast to the indirect mode, direct-mode cyanobactericidal activity has been far less frequently reported (Coyne et al., 2022; Kim et al., 2024). To date, only a limited number of bacterial strains, predominantly within the genus *Streptomyces*, have been confirmed to kill *Microcystis* exclusively through physical cell-to-cell contact, with no detectable algicidal activity in cell-free culture supernatants (Zeng et al., 2021). Despite such phenotypic observations, the molecular events underlying this mode of attack remain uncharacterized (Kim et al., 2024; Morón-López et al., 2024). In particular, little is known about how these bacteria recognize, approach, and attack cyanobacterial cells at the molecular level. These knowledge gaps have substantially limited the development of contact-dependent antagonism as a precise and sustainable biocontrol strategy against *Microcystis* blooms.

In this context, the present study reports the isolation and characterization of a novel cyanobactericidal bacterium, *Chromobacterium rhizoryzae* UM16, which exhibits direct cyanobactericidal activity against *Microcystis aeruginosa*. To elucidate the mechanisms underlying this contact-dependent killing activity, microscopic imaging and comparative proteomic analyses were conducted on UM16 cells cultured in the presence and absence of *M. aeruginosa*. The findings provide new mechanistic insights into direct-mode cyanobactericidal interactions and advance the development of bacteria-based biocontrol strategies for *Microcystis* bloom management.

## 2. Materials and methods

### 2.1. Isolation and identification of UM16

*Myriophyllum spicatum* (Eurasian watermilfoil) was collected in August 2023 from Yudeung Stream, Daejeon, South Korea (36.287°N, 127.377°E). At the time of sampling, the stream water exhibited a pH 8.13, temperature of 29.4°C, dissolved oxygen of 7.4 mg/L, and conductivity 238 μS/cm. Plant samples were transported to the laboratory in site water.

To isolate epiphytic bacteria, 5-cm apical shoots of *M. spicatum* were immersed in 30 mL of phosphate-buffered saline (PBS) in 50-mL conical tubes and vortexed three times for 10 s each. The resulting suspension was filtered through a 300-μm mesh to remove plant debris. Aliquots of 200 μL were spread onto five different agar media: Reasoner’s 2A (R2A), 0.1× R2A, Luria-Bertani (LB), nutrient agar (NA), and tryptic soy agar (TSA). Plates were incubated at 25°C and morphologically distinct colonies were subsequently isolated.

Bacterial strains were identified by 16S rRNA gene sequencing using the universal primers 27F (5′-AGAGTTTGATCATGGCTCAG-3′) and 1492R (5′-TACGGYTACCTTGTTACGACTT-3′) (Weisburg et al., 1991). Amplicons were analyzed using the EzBioCloud (https://www.ezbiocloud.net) and the NCBI GenBank using BLAST (https://www.ncbi.nlm.nih.gov/BLAST).

A total of 55 bacterial strains were screened for cyanobactericidal activity against *Microcystis aeruginosa* KW. For primary screening, bacterial strains were pre-cultured on their respective optimal agar media, harvested, and resuspended in BG11 medium. *M. aeruginosa* cultures (2 × 10^6^ cells/mL) were dispensed into 12-well plates (2 mL per well) and inoculated with a loopful of each bacterial colony in duplicate (Fig. 1). After two days of co-culture, 10 strains showing visible loss of cyanobacterial pigmentation were selected for secondary screening. For the secondary screening, bacterial suspensions were adjusted to OD_600_ values of 0.21–0.45 and inoculated into *M. aeruginosa* cultures (1 × 10^6^ cells/mL) at 10% (v/v) of the total culture volume (30 mL). Duplicate cultures were prepared for each strain, while control cultures received an equal volume of sterile BG11 medium. *M. aeruginosa* cell densities were determined by direct microscopic counting using a hemocytometer.

**Fig. 1.**
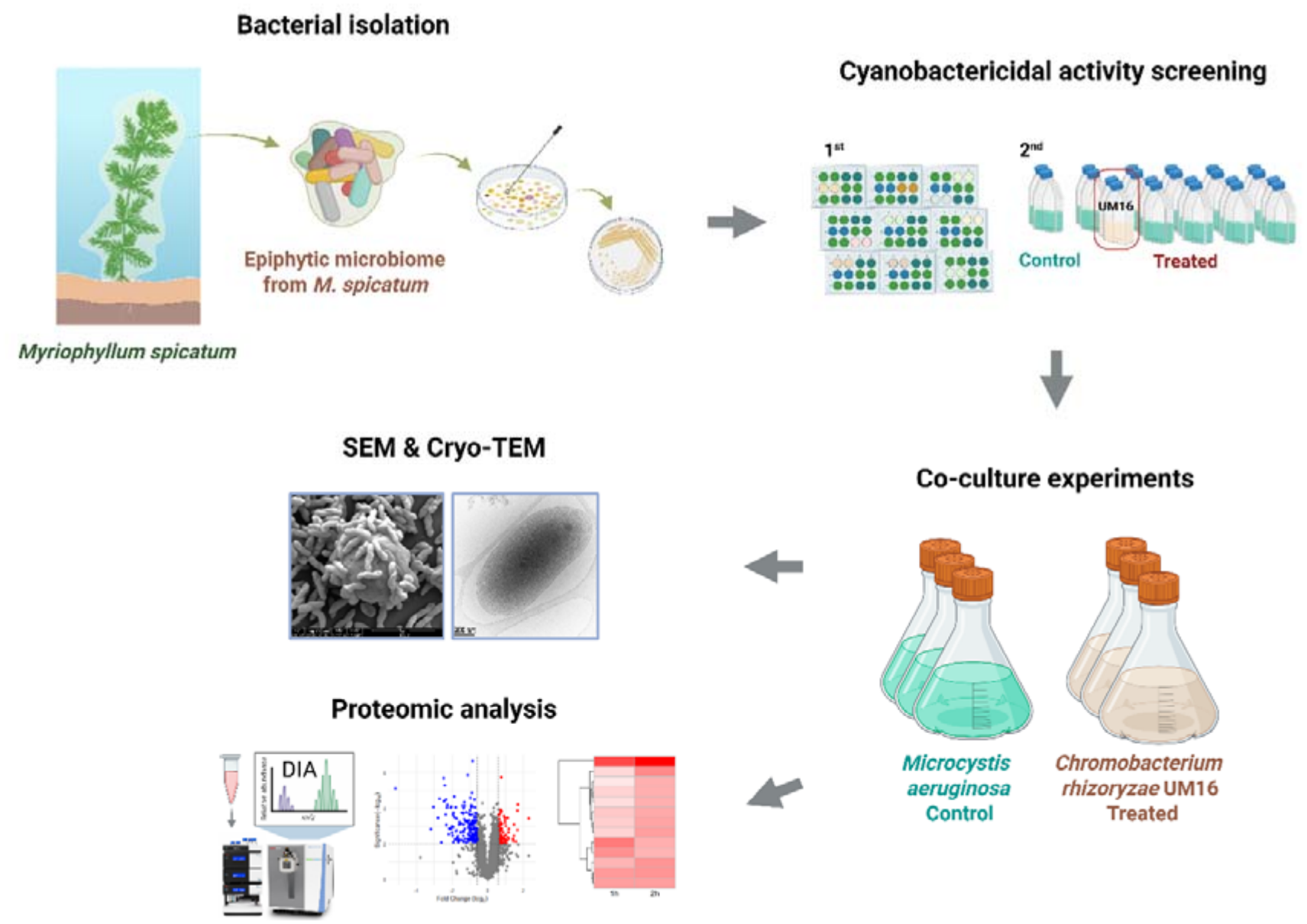
Experimental workflow for investigating *Chromobacterium rhizoryzae* UM16-mediated suppression of *Microcystis aeruginosa*.

### 2.2. Interaction assays between UM16 and M. aeruginosa

#### 2.2.1. Co-culture-based algicidal activity assays

*M. aeruginosa* KW was cultured in BG-11 medium at 25°C under continuous illumination (80 μmol photons/m^2^/s). UM16 was grown on R2A agar at 25°C for 3 days and resuspended in BG11 medium. To assess algicidal activity, UM16 suspension (OD_600_ = 0.4; 2.66 × 10^10^ CFUs/mL) was added to *M. aeruginosa* cultures (9.0 × 10^5^ cells/mL) at final concentrations of 5% or 10% (v/v). Triplicate cultures were maintained under the same conditions, while control cultures received equivalent volumes of sterile BG11 medium.

Active chlorophyll was measured using a Phyto-PAM fluorometer (Walz, Effeltrich, Germany) at 12, 24, 36, and 48 h. Algicidal activity was calculated as follows (Jeong et al., 2025):

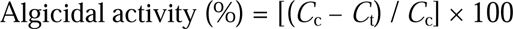

where *C*_c_ and *C*_t_ represent active chlorophyll values of the control and treatment groups, respectively.

#### 2.2.2. Determination of mode of algicidal action

To determine whether algicidal activity requires direct cell contact or is mediated by secreted metabolites, UM16 cultures (OD_600_ = 0.4) were centrifuged at 4500 rpm for 10 min. The resulting supernatant was filtered through a 0.2-μm cellulose acetate filter to obtain cell-free filtrate. Whole culture and cell-free filtrate were each added to *M. aeruginosa* cultures (9.0 × 10^5^ cells/mL) at a final concentration of 10% (v/v). Active chlorophyll was measured at 6, 12, 24, 36, and 48 h post-inoculation using a Phyto-PAM fluorometer. Algicidal activity was calculated as described in Section 2.2.1. Experiments were performed using three biological replicates.

#### 2.2.3. Species-dependent variation in algicidal efficacy among Chromobacterium

To compare algicidal efficacy among three *Chromobacterium* species (*C. rhizoryzae* UM16, *C. piscinae* KACC14583, and *C. violaceum* KACC11542), bacterial suspensions (OD_600_ = 0.38–0.4) were added to *M. aeruginosa* cultures (8.9 × 10^5^ cells/mL) at a final concentration of 10% (v/v). Active chlorophyll was measured at 24 h post-inoculation using a Phyto-PAM fluorometer. Algicidal activity was calculated as described in Section 2.2.1. Experiments were conducted using three biological replicates.

### 2.3. Interaction assays between UM16 and various microalgae

#### 2.3.1. Target selectivity assay against diverse microalgal strains

The algal target spectrum of *C. rhizoryzae* UM16 was tested against multiple cyanobacterial and eukaryotic microalgal species. Cyanobacterial strains included toxic *Microcystis aeruginosa* KW and UTEX 2385, non-toxic *M. aeruginosa* UTEX 2386, *Dolichospermum* sp. A105, *Aphanothece* sp., and *Synechocystis* sp. Green algal strains included *Scenedesmus obliquus* UTEX 383, *Selenastrum capricornutum* UTEX 1648, and *Parachlorella* sp. (Konkuk University). *C. rhizoryzae* UM16 cultures (OD_600_ = 0.4) were added to each algal culture at a final concentration of 10% (v/v). Initial algal concentrations ranged between 10^5^ and 10^6^ cells/mL. Algicidal effects were assessed after 2 days by measuring algal cell densities using a hemocytometer. Experiments were performed in duplicate.

#### 2.3.2. Chemotaxis assay

To determine whether UM16 exhibits chemotactic attraction toward specific algal strains, three algal strains (*Microcystis aeruginosa* KW, *Selenastrum capricornutum*, and *Parachlorella* sp.) were tested. The assay was conducted using a 24-well plate system based on the assay described by Raina et al. (2022), with BG11 medium serving as the control. Algal biomass was standardized to OD_700_ values of 0.17–0.19. For *M. aeruginosa*, the initial density was approximately 9.0 × 10^6^ cells/mL (6.0 × 10^6^ cells/mL after dilution with agar). Algal cultures were mixed with 0.3% (w/v) low-temperature Bacto-agar (< 40°C) and dispensed into wells (1 mL per well; three biological replicates). After solidification, each well was overlaid with 2 mL of sterile BG11 medium. Plates were sealed with breathable membranes perforated with five holes (2 mm diameter). To prevent movement, the well plates were placed onto an evenly spread layer of 1.5% (w/v) agar within the containers and allowed to solidify for secure stabilization. Subsequently, 50 mL of *C. rhizoryzae* UM16 suspension (OD_600_ = 0.4) in BG11 was added to the container, fully immersing the entire well plate. After 2 h of incubation, the well plates were removed from the containers, the sealing membrane was removed, and the OD_600_ of the medium in each well was measured. Increased OD_600_ values indicate bacterial accumulation in response to chemotactic attraction. The chemotactic index was calculated by dividing the OD_600_ value of each treatment well by the mean OD_600_ value of the control wells (Raina et al., 2022).

#### 2.3.3. Assessment of algicidal efficacy in field-collected Microcystis bloom

To examine the cyanobactericidal activity of *C. rhizoryzae* UM16 against natural *Microcystis* blooms, bloom water was sampled in August 2024 from Daechung Reservoir, South Korea. The initial active chlorophyll level of the *Microcystis* bloom was 50.8 μg/L. *C. rhizoryzae* UM16 cultures (OD_600_ = 0.4) were added to the treatment group at a final concentration of 10% (v/v). Experiments were conducted using three biological replicates. Chlorophyll fluorescence was measured at 1, 3, 6, and 9 days post-inoculation using a Phyto-PAM fluorometer.

### 2.4. Microscopic characterization of M. aeruginosa cell damage

Co-cultured cells were harvested for scanning electron microscopy (SEM) by centrifugation at 1370 × g for 15 min and fixed in 2.5% paraformaldehyde and 2.5% glutaraldehyde in PBS (0.1 M, pH 7.2) at 4°C. Samples were rinsed twice with 0.1 M PBS and post-fixed in 1% osmium tetroxide for 1 h at room temperature. Dehydration was performed using a graded ethanol series (40 to 100%), followed by critical-point drying using liquid carbon dioxide. Samples were sputter-coated with gold using a Polaron SC502 coater (Le et al., 2022) and imaged using a Quanta™ 250 FEG SEM (FEI Company, USA).

Cryogenic transmission electron microscopy (Cryo-TEM) imaging was performed using 200-kV Glacios and 300-kV Krios microscopes (Thermo Fisher Scientific) at the KAIST Analysis Center for Research Advancement (KARA), KAIST, South Korea. Grids were prepared by applying 2.5 μL of freshly harvested co-culture samples (30 min to 1 h after co-culture initiation) onto glow-discharged lacey and Quantifoil carbon grids (Yu et al., 2025). Samples were blotted under controlled humidity, plunge-frozen in liquid ethane, and imaged under low-dose conditions using a direct electron detector.

### 2.5. Comparative proteomic analysis

#### 2.5.1. Co-culture conditions and cell harvesting

For comparative proteomic analysis, high-density co-cultures were established to determine optimal harvesting time points. *C. rhizoryzae* UM16 (OD_600_ = 0.4) was added to *M. aeruginosa* cultures at 50% (v/v), resulting in a final *M. aeruginosa* density of 1.3 × 10^6^ cells/mL. Controls received an equal volume of sterile BG11 medium. Three experimental conditions were prepared: *C. rhizoryzae* monoculture, *M. aeruginosa* monoculture, and co-culture of *C. rhizoryzae* and *M. aeruginosa*. To determine the optimal harvesting time, cell density was monitored at 2-h intervals to identify the time points at which *M. aeruginosa* cells exhibited significant lysis while retaining sufficient biomass for proteomic analysis (Fig. S1A). Cells were harvested at 1 and 2 h post-inoculation, and bacterial viability in BG11 medium was confirmed by monitoring OD_600_ values (Fig. S1B). For each sample, 50-mL cultures were centrifuged at 4500 rpm for 20 min. Pellets were transferred to 2-mL tubes, washed three times with 1 mL of PBS, and centrifuged. The supernatant was discarded after the final wash. All experiments were performed in biological triplicates.

#### 2.5.2. Protein extraction and sample preparation

Cell pellets were lysed in 300 μL of 5% SDS prepared in 0.1 M TEAB buffer. The lysates were sonicated to shear genomic DNA and RNA, followed by heating at 95°C for 5 min. After centrifugation at 12,000 × g for 10 min, the supernatants were transferred to new 1.5-mL tubes. Protein concentrations were measured using a Dilution-Free Rapid Gold BCA Protein Assay Kit (Thermo Fisher Scientific, p/n A55860). For proteolytic digestion, 100 μg of protein from each sample was processed using S-trap Micro columns (PROTIFI, part no. C02-micro-80) according to the manufacturer’s protocol (v4.7). Trypsin/Lys-C Mix (2 μg; Pierce, part no. A40009) was added to each sample, followed by overnight incubation at 37℃. Eluted peptides were quantified using a Quantitative Fluorometric Peptide Assay (Thermo Fisher Scientific, p/n 23290) and samples were dried using SpeedVac vacuum concentrator.

#### 2.5.3. LC–MS/MS analysis

LC-MS/MS analysis was performed using an RSLCnano UltiMate 3000 system coupled to an Orbitrap Exploris 240 mass spectrometer (Thermo Fisher Scientific). Each sample was reconstituted in the initial mobile-phase solution to a final concentration of 0.2 μg/μL, and 5 μL was loaded onto a trap column (Acclaim™ PepMap™ 100, 75 μm × 2 cm, C18, 3 μm; PN 164535) and subsequently separated using an analytical column (Double nanoViper™ PepMap™ Neo, 75 μm × 500 mm, C18, 2 μm; PN DNV75500PN). The column temperature was set to 60℃. The mobile phases consisted of 0.1% formic acid in water (buffer A) and 0.1% formic acid in acetonitrile (buffer B). The following gradient was used at a flow rate of 300 nL/min: 2% to 20% buffer B over 101 min, followed by 20% to 32% buffer B over 19 min.

The survey scan settings are as follows: two MS scans from *m/z* 400 to 700 and from *m/z* 700 to 1000, resolution = 30,000, AGC = 300%. The DIA scan settings are as follows: HCD collision energy = 30%, resolution = 30,000, precursor range from *m/z* 400 to 700 and *m/z* 700 to 1000, AGC = 3000%. In DIA scans, mass list table was set to 50 windows of 6 *m/z* isolation width.

#### 2.5.4. Proteomic annotation and data analysis

Raw DIA data were analyzed using DIA-NN (version 1.9.2). During DIA-NN processing, two spectral libraries were generated by the program (library-free DIA) using protein databases from NCBI: *Chromobacterium rhizoryzae* (NCBI RefSeq assembly GCF_020544465.1) and *Microcystis aeruginosa* KW (NCBI RefSeq assembly GCF_002025445.1). Statistical analysis was performed using Perseus (version 2.1.4.0) based on the “report.pg_matrix.tsv” file generated by DIA-NN.

Protein intensities were normalized and log_2_-transformed. During transformation, zero values were converted to invalid values (NaN). Protein groups containing two or more invalid values in at least one experimental group were excluded from further analysis. Missing values were filled from a normal distribution. Then, *p*-value was calculated using Student’s *t*-test. Differentially expressed protein groups were identified based on fold-change and *p*-value thresholds. Raw data are available via ProteomeXchange with identifier PXD079811 (Perez-Riverol et al., 2016).

## 3. Results

### 3.1. Identification of Chromobacterium rhizoryzae UM16

A total of 55 bacterial strains were isolated from the epiphytic microbiota of *Myriophyllum spicatum*. Initial 2-day screening against *M. aeruginosa* identified 10 candidate strains. Secondary screening revealed that strain UM16 exhibited the strongest algicidal activity, reducing active chlorophyll by 91.7% at day 1, 99.4% at day 2, and 100% at day 3 (Fig. S2). Other strains demonstrated no consistent inhibitory effects.

UM16 was most closely related to *Chromobacterium rhizoryzae* (99.86%), followed by *C. haemolyticum* (99.64%) and *C. fluminis* (99.14%), based on 16S rRNA gene sequence analysis. Colonies on agar plates were smooth and tan-colored (Fig. S3A), and cells were rod-shaped with a single polar flagellum, measuring approximately 0.5 μm in width and 1.5–2 μm in length (Fig. S3B–C). Based on these phylogenetic, phenotypic, and morphological characteristics, strain UM16 (KCTC 19183P) was identified as *Chromobacterium rhizoryzae*.

### 3.2. Interaction outcomes between C. rhizoryzae UM16 and M. aeruginosa

*C. rhizoryzae* UM16 showed concentration-dependent algicidal activity against *M. aeruginosa* KW (Fig. 2A). The 10% (v/v) treatment strongly inhibited *Microcystis* growth, suppressing it by 77.5% and 92.5% at days 1 and 2, respectively. However, the lower-concentration treatment (5% v/v) showed no significant inhibitory effect.

**Fig. 2.**
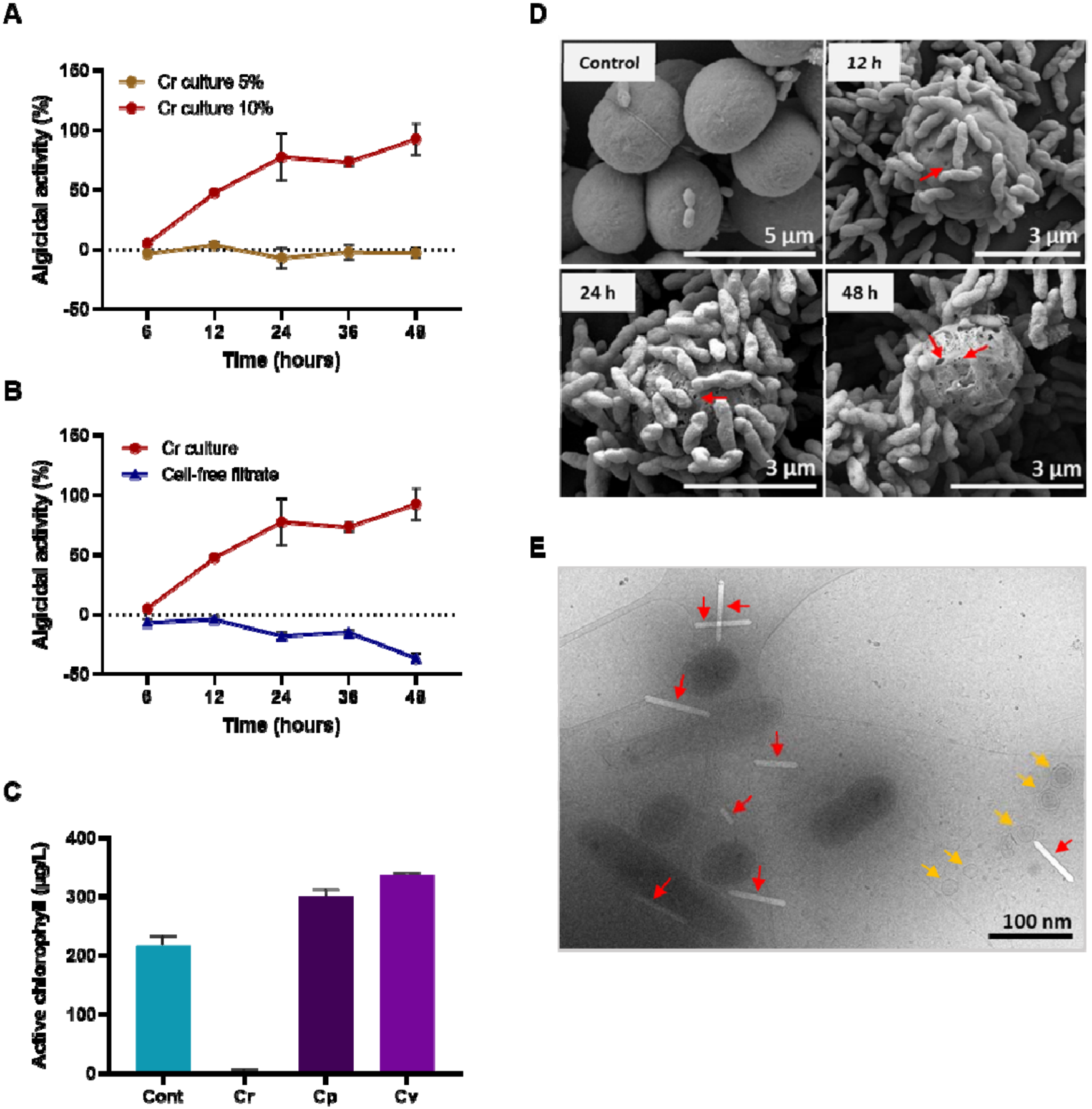
Algicidal activity of *Chromobacterium rhizoryzae* UM16 (Cr) against *Microcystis aeruginosa*. **A**, time-course analysis of algicidal activity at different UM16 concentrations (5% and 10% v/v). **B**, comparison of live bacterial culture versus cell-free filtrate, demonstrating contact-dependent nature of the inhibitory effect. **C**, active chlorophyll level comparison among *Chromobacterium* species and control: Cr, *Chromobacterium rhizoryzae* UM16; Cp, *C. piscinae*; Cv, *C. violaceum*; Cont, Control. Data are means ± standard deviation (SD) from biological triplicates. **D**, scanning electron microscopy (SEM) images showing time-dependent interaction between Cr and *M. aeruginosa* cells (12, 24, and 48 h). Structural disruption of *M. aeruginosa* cells is indicated by red arrows. **E**, cryogenic transmission electron microscopy (Cryo-TEM) image showing cellular remnants of *M. aeruginosa* cells, with gas vesicles (red arrows) and other vesicle-like structures (yellow arrows).

To determine the mode of algicidal action, two different *Chromobacterium* preparations were tested: whole culture and cell-free filtrate. Significant inhibition was observed only in the whole-culture treatment (Fig. 2B). Cell-free filtrate resulted in higher active chlorophyll levels than the control, suggesting that direct cell-to-cell contact is required for algicidal activity.

Species-dependent variation in algicidal efficacy was observed among the tested *Chromobacterium* species: *C. rhizoryzae* UM16 (Cr), *C. piscinae* (Cp), and *C. violaceum* (Cv). Only Cr demonstrated strong algicidal activity, suppressing *Microcystis* growth by an average of 98% within 1 day (Fig. 2C). In contrast, neither Cp nor Cv exhibited inhibitory effects. While control cultures showed an average active chlorophyll of 217 μg/L, both Cp and Cv treatments exceeded 300 μg/L.

SEM analysis revealed progressive morphological alterations in *M. aeruginosa* during co-culture with *C. rhizoryzae* UM16 (Fig. 2D). Control cells exhibited smooth and intact surfaces, whereas UM16-exposed cells showed marked structural disruption with distinct pore formation on the cell surface (red arrows). The pore structures became more pronounced with increasing co-culture duration. Cryo-TEM analysis further revealed ultrastructural remnants of *Microcystis* cells, including gas vesicles and other vesicle-like structures clearly visible within the residual cellular material (Fig. 2E).

### 3.3. Target selectivity of C. rhizoryzae UM16

#### 3.3.1. Target selectivity among diverse algal species

*C. rhizoryzae* UM16 showed selective algicidal activity against specific algal species. Among the nine algal strains tested [three *Microcystis aeruginosa* strains (KW, UTEX 2385, and UTEX 2386), three additional cyanobacteria (*Dolichospermum* sp. A105, *Aphanothece* sp., and *Synechocystis* sp.), and three green algae (*Selenastrum capricornutum*, *Scenedesmus obliquus*, and *Parachlorella* sp.)], only the *M. aeruginosa* strains and *Dolichospermum* sp. A105 were strongly inhibited (Figs. 3A and S4). In contrast, *Aphanothece*, *Synechocystis*, *Selenastrum*, and *Scenedesmus* exhibited enhanced growth in response to *Chromobacterium* treatment, whereas *Parachlorella* was slightly inhibited (6% inhibition after 2 days).

**Fig. 3.**
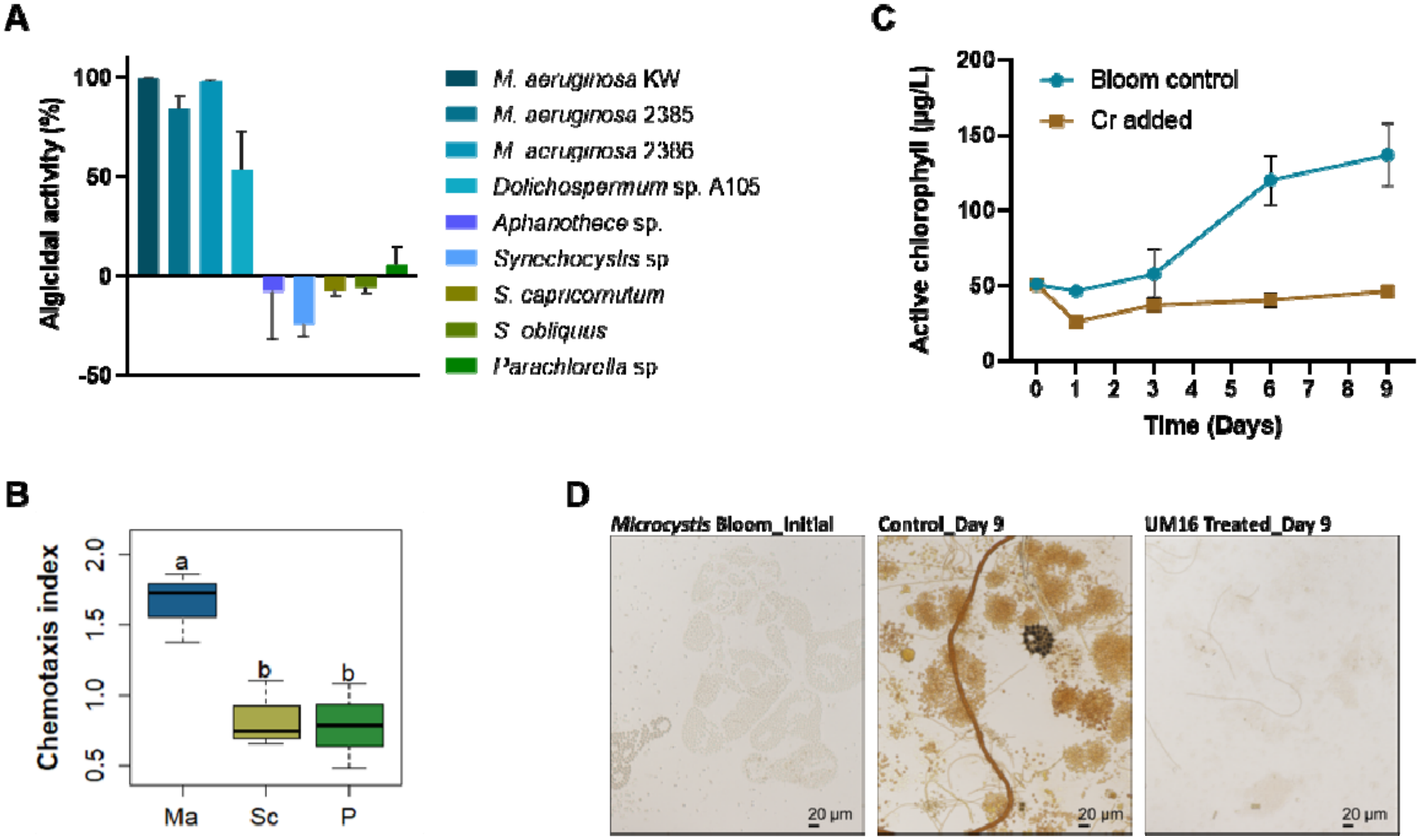
Genus-specific algicidal activity and chemotactic response of *Chromobacterium rhizoryzae* UM16 (Cr). **A**, algicidal activity against different cyanobacterial and green algal strains after 2 days. **B**, chemotactic response toward various algal strains. Ma, *M. aeruginosa*; Sc, *Selenastrum capricornutum*; P, *Parachlorella* sp. Box plots show median with interquartile range. Letters indicate statistical significance groups. Tukey’s HSD post hoc analysis revealed significant differences between Ma and both green algal strains, Sc and P (*p* < 0.05). **C**, decline in active chlorophyll in natural *Microcystis* bloom water after 9 days of Cr inoculation. Data in A–C are means ± SD. **D**, microscopic image comparison between *Microcystis* bloom control and UM16-treated samples at day 9 of co-culture.

#### 3.3.2. Chemotactic attraction toward M. aeruginosa

Quantitative chemotaxis assay demonstrated selective bacterial attraction toward *M. aeruginosa* (Ma) (Fig. 3B). UM16 showed a significantly stronger chemotactic response to *M. aeruginosa* (median chemotactic index 1.7) than to *S. capricornutum* (Sc) and *Parachlorella* sp. (P), both of which showed median indices of 0.8, representing an approximately twofold difference. Tukey’s HSD post hoc analysis revealed significant differences between Ma and both green algal strains, Sc and P (*p* < 0.05). No significant difference was observed between the two green algal species.

#### 3.3.3. Algicidal efficacy in field-collected Microcystis bloom water

*C. rhizoryzae* UM16 demonstrated effective algicidal activity against field-collected *Microcystis* bloom sample (Fig. 3C). In the control group, active chlorophyll levels increased substantially from an initial value of 51 μg/L to 137 μg/L by day 9. In contrast, the 10% (v/v) UM16-treated group exhibited immediate inhibition, with active chlorophyll levels decreasing to 26 μg/L on day 1 and remaining below an average of 46 μg/L throughout the 9-day period. Microscopic examination revealed that the control group maintained intact *Microcystis* colonial structures together with various coexisting algal species at day 9 (Fig. 3D). However, the UM16-treated group exhibited fragmented *Microcystis* colonies, reduced cell density, and compromised cellular integrity, while other algae, including *Scenedesmus* and filamentous *Limnothrix*, largely retained their morphological structures.

### 3.4. Interaction-induced ultrastructural remodeling of C. rhizoryzae UM16

Cryo-TEM analysis revealed extensive ultrastructural remodeling in *C. rhizoryzae* UM16 during interaction with *M. aeruginosa* (Fig. 4). Distinct structural features included chemotaxis receptor arrays (Fig. 4A), altered envelope curvature (Fig. 4B), and elongated secretion system-like structures (Figs. 4C, S5A–B, and S5C, blue dashed circle). Tailocin-like particles were also observed, including R-type structures with a sheath width of approximately 16.4 nm and an inner tube width of 5.3 nm (Figs. 4D and S5C–D, red dashed circles), as well as F-type structures (Fig. S5D, green dashed circle; Fig. S5E). In addition, pili-like structures with widths ranging from approximately 9 to 13.3 nm were detected (Figs. 4E and S5F).

**Fig. 4.**
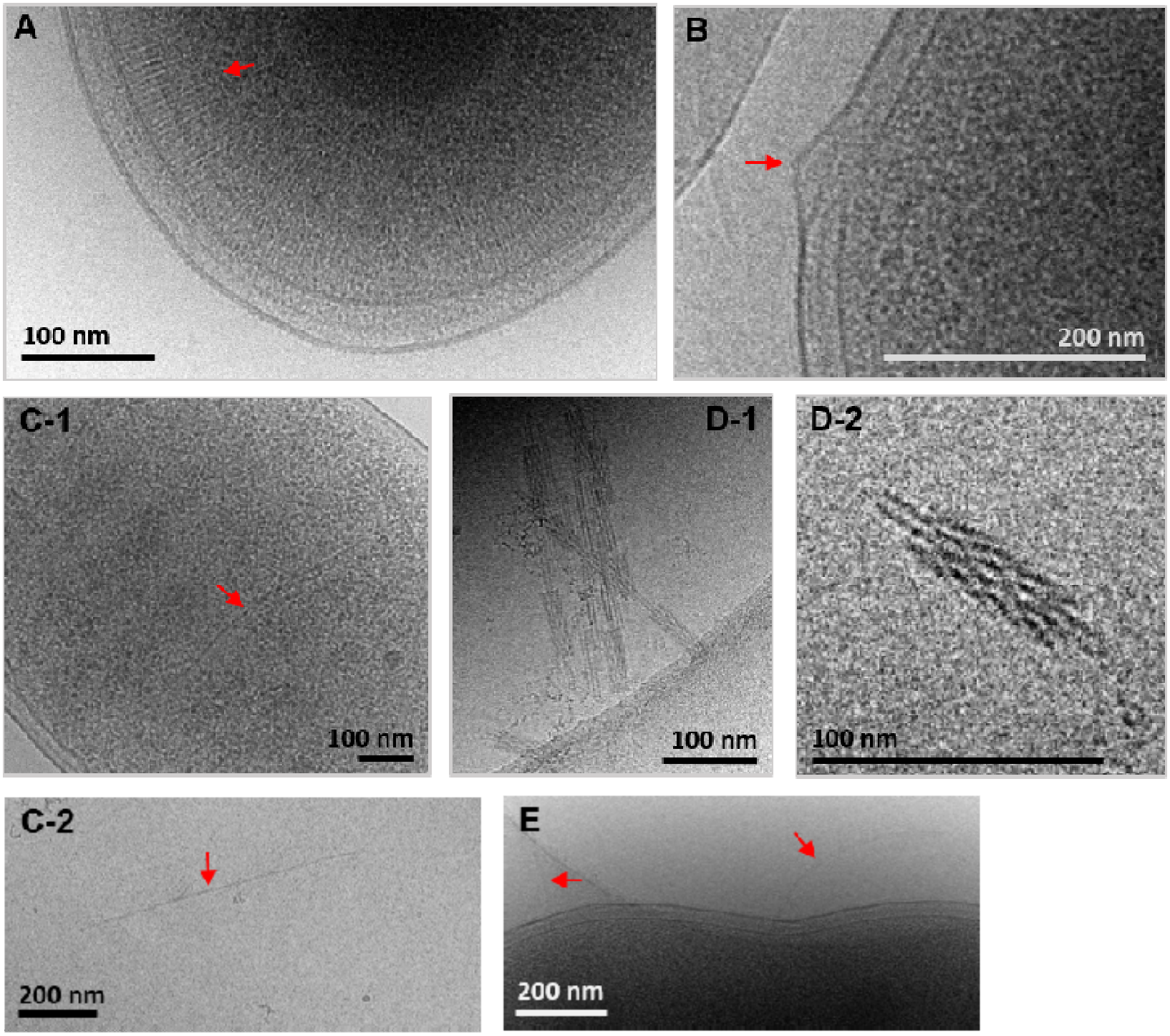
Cryo-TEM analysis of ultrastructural features and extracellular nanostructures of *C. rhizoryzae* UM16. (**A**) chemotaxis receptor arrays as intracellular structures, (**B)** altered cell envelope curvature, (**C)** elongated secretion system-like structures, (**D)** tailocin-like particles in the extracellular space, and (**E)** pili-like structures.

### 3.5. Comparative proteomic profiling during co-culture

#### 3.5.1. Coordinated proteomic response of C. rhizoryzae UM16

Proteomic analysis of *C. rhizoryzae* UM16 during interaction with *M. aeruginosa* KW revealed coordinated upregulation of transport and motility functions, accompanied by downregulation of growth-related proteins (Fig. S6). Multiple functional protein groups were significantly upregulated in *C. rhizoryzae* UM16 during co-culture (Figs. 5 and S7). Supplementary Fig. S7 presents the complete set of proteins within each functional category, whereas Fig. 5 highlights representative upregulated proteins exceeding the defined threshold (≥ 1.5-fold increase).

**Fig. 5.**
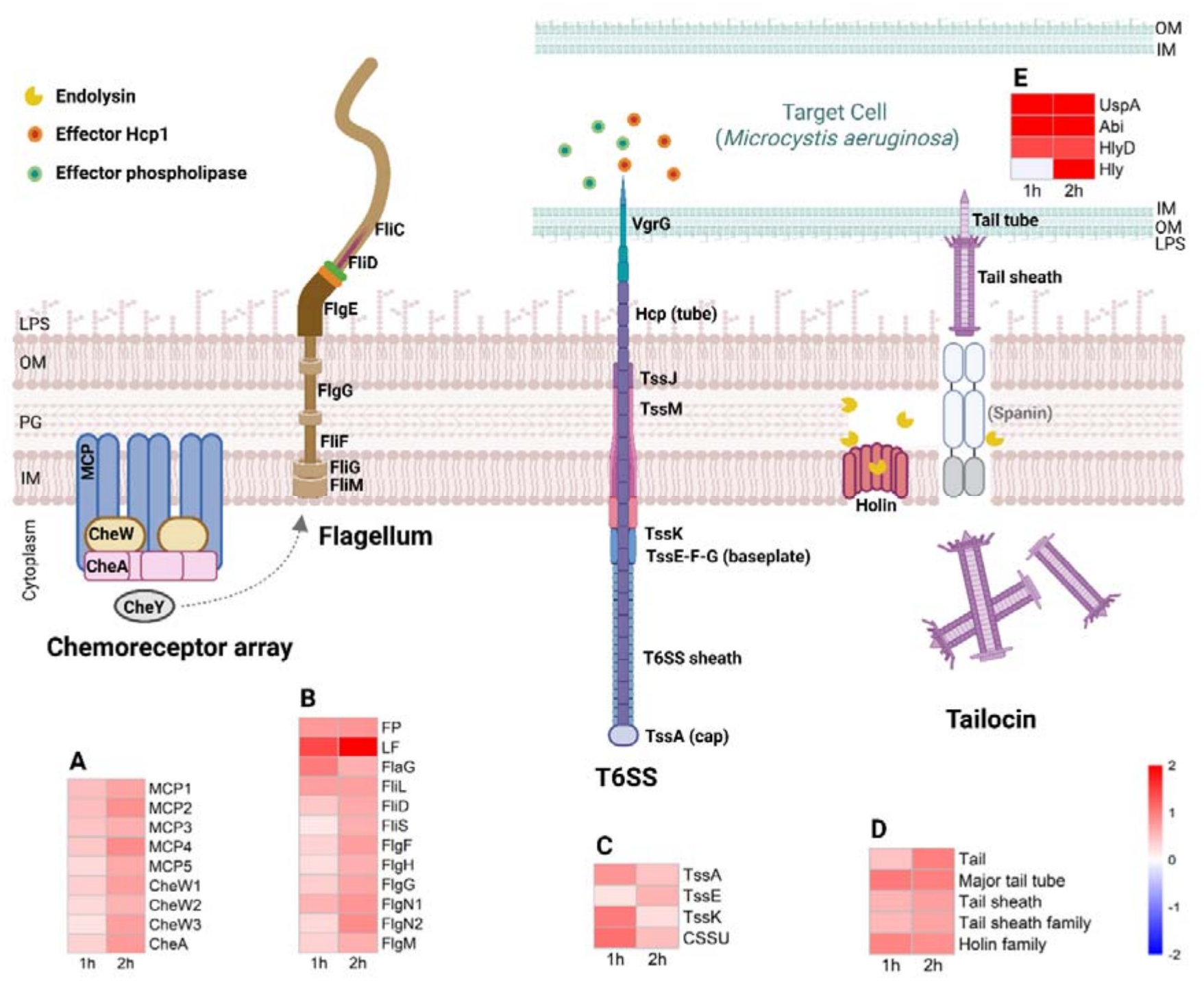
Integrated model and proteomic profiling of antagonistic systems during interaction between *C. rhizoryzae* UM16 and *M. aeruginosa* KW. The schematic illustration depicts chemotactic receptors, flagellar motility, the type VI secretion system (T6SS), and tailocin-like particles of UM16 directed toward the target cell (*M. aeruginosa*). Effector proteins (Hcp1, phospholipases, and toxins) with endolysins are indicated using distinct colors and symbols. Heatmaps show differential protein expression at 1 h and 2 h during co-culture for: (**A**) chemotaxis-related proteins, including MCP (methyl-accepting chemotaxis protein); (**B**) Flagellar components, including FP (flagella protein) and LF (lateral flagellin); (**C**) T6SS machinery, including CSSU (contractile sheath small subunit); (**D**) tailocin-related proteins, including tail protein detected in *C. rhizoryzae* UM16; and (**E**) stress and defense associated proteins, including UspA (universal stress protein A), detected in *M. aeruginosa* KW. The color scale represents log_2_ fold change. Only proteins with log_2_FC ≥ 0.585 (≥ 1.5-fold increase) were retained. OM, outer membrane; IM, inner membrane; PG, peptidoglycan; LPS, lipopolysaccharide. Commonly used protein abbreviations are presented without expansion. Proteins with identical annotations were arbitrarily assigned numeric suffixes (e.g., MCP1, MCP2, and MCP3).

Chemotaxis-related proteins exhibited differential regulation during co-culture. Most subsets of methyl-accepting chemotaxis proteins (MCPs) and CheA/CheW signaling components increased, while specific others were downregulated (Figs. 5A and S7A). Flagellar proteins also generally increased, particularly at 2 h, whereas smaller subsets were downregulated (Figs. 5B and S7B). Notably, lateral flagellin (LF), a filament subunit, showed a marked increase relative to other flagellar components. The identified proteins encompassed multiple structural components, including the flagellar biosynthesis protein FlaG; basal body components FlgH, FlgG, FlgF, and FliL; capping protein FliD; and export/regulatory factors FliS, FlgM, and FlgN.

Type VI secretion system (T6SS) components were largely upregulated during co-culture (Fig. S7C). Among these, baseplate subunit TssE exhibited higher abundance at 2 h, whereas TssK (the contractile sheath small subunit) and TssA were more abundant at 1 h than at 2 h (Fig. 5C). Phage tail-related proteins corresponding to tailocin structures were enriched across both time points (Figs. 5D and S7D). The major tail tube protein and holin family protein were slightly more abundant at 1 h, whereas other proteins showed increased levels at 2 h. In particular, the tail protein exhibited a pronounced increase of more than twofold.

Hydrolase- and peptidase-associated proteins, including cysteine hydrolases, metallopeptidases, and multiple peptidase family proteins, were also elevated during co-culture (Fig. S7E). Lipase-related proteins, including patatin-like phospholipase family proteins, and phospholipase D-like domain-containing proteins, exhibited a trend toward higher abundance at 2 h compared to 1 h, although these changes did not exceed the defined threshold. Notably, a T6SS-associated phospholipase effector containing a Tle1-like catalytic domain was also identified within this cluster (Figs. S7C and S7F). Pilus-related proteins showed relatively stable expression, with slight upregulation in most components (Fig. S7G).

#### 3.5.2. Photosystem disruption and defense activation in M. aeruginosa KW

Proteomic profiling of *M. aeruginosa* KW revealed time-dependent changes in stress- and defense-related proteins during co-culture with *C. rhizoryzae* UM16 (Fig. S8). The universal stress protein UspA, abortive infection (Abi) protein, and hemolysin D (HlyD) maintained high abundance at both time points (Fig. 5E). In contrast, hemolysin (Hly) was detected at low level at 1 h, but was strongly upregulated at 2 h.

Notably, multiple photosystem I and II components, including reaction center subunits, core proteins, and assembly factors, decreased in abundance during co-culture (Fig. 6). Most photosystem-associated proteins were markedly downregulated, indicating substantial disruption of the photosynthetic machinery. Downregulated proteins included photosystem II components such as the manganese-stabilizing polypeptide, oxygen-evolving complex protein PsbP, D2 protein, Psb28, and S4 domain protein, as well as photosystem I components including reaction center subunit IV, core protein PsaA, and assembly proteins Ycf3 and Ycf4. By comparison, only a limited subset of proteins showed increased abundance, including photosystem I reaction center subunits II, III, and XI; the iron-sulfur center protein PsaC; and photosystem II-associated proteins such as PsbQ, Psb27, extrinsic protein, and chlorophyll-binding protein CP47.

**Fig. 6.**
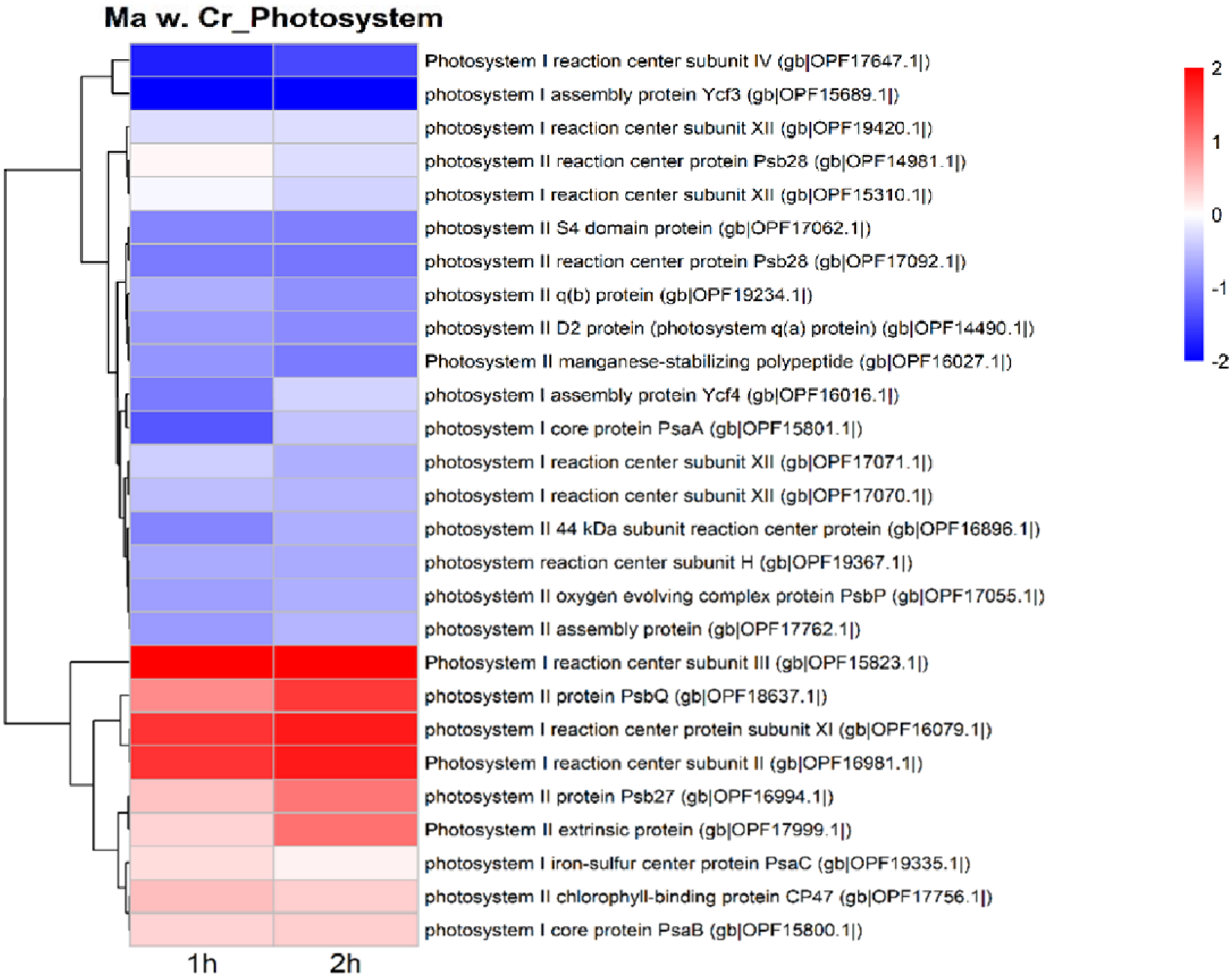
Changes in photosystem protein expression in *Microcystis aeruginosa* during UM16 treatment. Heatmap shows temporal expression of photosynthetic machinery components at 1 h and 2 h. Color scale represents log₂ fold change with hierarchical clustering.

## 4. Discussion

Cyanobacterial harmful algal blooms, particularly those dominated by *M. aeruginosa*, pose increasing threats to freshwater ecosystems and public health worldwide. Although diverse biological control strategies have been explored, most rely on secreted algicidal compounds that may lack target specificity and raise concerns regarding secondary pollution. In this study, we identified and characterized *C. rhizoryzae* UM16, a cyanobactericidal bacterium isolated from the submerged freshwater macrophyte *Myriophyllum spicatum*. UM16 suppressed *Microcystis* through direct contact-dependent mechanisms. Using an integrated approach combining co-culture assays, microscopic imaging (SEM and cryo-TEM), and comparative proteomics, we demonstrated that *C. rhizoryzae* UM16 mediates rapid and selective lysis of *Microcystis* cells. This process appears to involve chemotactic targeting, physical attachment, and the coordinated deployment of T6SS, tailocins, and lytic enzymes. These findings reveal a mechanistically distinct mode of antagonism between bacteria and cyanobacteria and provide molecular insights into contact-dependent biocontrol strategies for bloom management.

### 4.1. Identification and taxonomic characterization of a cyanobactericidal strain of C. rhizoryzae

In this study, we isolated and characterized *Chromobacterium rhizoryzae* UM16 (KCTC 19183P) as a potent cyanobactericidal bacterium from the epiphytic microbiome of *M. spicatum*. *C. rhizoryzae* is a Gram-stain-negative, facultatively anaerobic, rod-shaped, motile bacterium with tan-colored colonies (Zhou et al., 2016). To our knowledge, this is the first report describing cyanobactericidal activity in this species. The genus *Chromobacterium* is known for producing diverse bioactive secondary metabolites, including violacein, and several species have been reported to exhibit antibacterial and antifungal properties (Batista and Da Silva Neto, 2017; Durán and Menck, 2001). However, contact-dependent suppression of cyanobacteria has not previously been documented in *C. rhizoryzae*.

*C. rhizoryzae* UM16 exhibited strong and rapid contact-dependent cyanobactericidal activity against *Microcystis*, achieving near-complete suppression within 48 h (Fig. 2). This finding expands the diversity of known cyanobactericidal bacteria and provides a notable example of rapid and effective bloom suppression (Kang et al., 2024; Kim et al., 2024; Morón-López et al., 2024). The contact-dependent nature of this activity, evidenced by the absence of inhibition in cell-free filtrate treatment group, distinguishes *C. rhizoryzae* UM16 from cyanobactericidal bacteria that rely primarily on diffusible algicidal compounds. Further mechanistic insights into this activity are discussed in Section 4.2.

From an ecological perspective, the isolation of *C. rhizoryzae* UM16 from the submerged macrophyte *M. spicatum* is of particular relevance. Although *M. spicatum* is widely recognized for its allelopathic effects against the harmful cyanobacterium *Microcystis* (Gao et al., 2022; Jeong et al., 2021; Mohamed, 2017), our findings suggest that the epiphytic microbiomes play a significant role in cyanobacterial suppression. The identification of UM16 and characterization of its cyanobactericidal mechanism provide new insight into how symbiotic bacteria may contribute to the anti-cyanobacterial activity associated with *M. spicatum*. Collectively, these results support a potential ecological role for epiphytic bacteria in mediating interactions between macrophytes and cyanobacteria.

### 4.2. Contact-dependent suppression

The combined evidence from filtrate assays, microscopic imaging, and comparative proteomic profiling strongly supports contact-dependent mechanisms underlying *M. aeruginosa* suppression by *C. rhizoryzae* UM16. The absence of suppressive activity in cell-free filtrates of UM16 cultures provides critical evidence against diffusible antimicrobial compounds as the primary mechanism of action (Fig. 2B). Previous studies have shown that many bacterial antagonists of cyanobacteria operate through secreted algicidal compounds that retain activity in cell-free filtrate preparations (Coyne et al., 2022; Kang et al., 2024). For example, indirect-mode cyanobactericidal bacteria, including *Bacillus* spp. (Boonbangkeng et al., 2022; Hou et al., 2023; Liu et al., 2022; Liu et al., 2023), produce extracellular compounds effective against *M. aeruginosa* without requiring direct cell contact, while *Paucibacter aquatile* employs both direct and indirect antagonistic mechanisms (Le et al., 2022). The absence of inhibitory activity in UM16 filtrates indicates that the suppressive mechanism requires the physical presence of viable bacterial cells rather than diffusible extracellular factors. This finding aligns with previously described contact-dependent bacterial predation systems, such as those observed in *Bdellovibrio* species (Negus et al., 2017; Smith et al., 2023; Wucher et al., 2021) and other obligate predatory bacteria (Davis et al., 2024), which require direct attachment to prey cells for efficient lysis.

SEM analysis consistently demonstrated close physical interactions between *C. rhizoryzae* UM16 and *M. aeruginosa* cells during co-culture, with bacterial cells frequently observed adhering to the surface of target cells (Fig. 2D). This ultrastructural analysis clearly revealed pore formation on the *M. aeruginosa* cell surface, providing direct evidence of membrane disruption during contact-dependent attack. These observations support a mechanism requiring direct cell-to-cell contact for effective antimicrobial activity, consistent with other forms of contact-dependent bacterial antagonism (Jeong et al., 2025; Russell et al., 2011; Zhang et al., 2024).

Proteomic analysis of *C. rhizoryzae* UM16 during co-culture with *M. aeruginosa* KW revealed significant enrichment of proteins associated with bacterial chemotaxis, motility, and contact-dependent antagonistic systems (Figs. 5 and S7). Multiple MCPs and core signaling components of the chemotaxis pathway increased in abundance, indicating augmented chemoreception for detecting chemical cues released by target cells (Coyne et al., 2022; Negus et al., 2017; Zhang et al., 2024). The coordinated upregulation of flagellar proteins, including both polar and lateral flagellar components, further supports increased motility driving target-seeking behavior (Jarrell and McBride, 2008; McCarter, 2001). Additionally, several type IV pilus-related proteins were upregulated, indicating enhanced capacity for surface attachment and target cell recognition (Evans et al., 2007; Fronzes et al., 2008; Lambert et al., 2006). These proteomic signatures are highly consistent with a mechanism reliant on direct cell-to-cell contact rather than diffusible antimicrobial compounds.

Several T6SS-associated proteins showed increased abundance during co-culture (Figs. 5C and S7C). The T6SS is a contact-dependent secretion apparatus that requires direct cell-to-cell contact or very close proximity for effective function (Cherrak et al., 2019; Lien et al., 2024). Structurally, the reported inner diameters of T6SS sheaths are approximately 8 nm in the extended state and 11 nm in the contracted state (Wang et al., 2017). This system has been implicated in interbacterial competition and predatory interactions across diverse bacterial taxa through the direct delivery of toxic effector proteins into target cells (Cianfanelli et al., 2016; Fridman et al., 2020; Navarro-Garcia et al., 2019). The dimensions of the secretion system-like structures observed by cryo-TEM were broadly consistent with previously reported T6SS sheath architectures (Fig. S5). The enrichment of T6SS-associated proteins in *C. rhizoryzae* UM16 during the interaction with *M. aeruginosa*, including a phospholipase effector containing a Tle1-like catalytic domain, strongly suggests the involvement of T6SS-mediated antagonism in contact-dependent suppression (Flaugnatti et al., 2020; Russell et al., 2013).

Phage tail-like proteins were also enriched during co-culture. The detection of these proteins in the absence of corresponding capsid proteins, together with cryo-TEM observations of contractile tail-like structures, is consistent with the presence of R-type phage tail-like bacteriocins (PTLBs; tailocins) (Backman et al., 2024; Ibarguren et al., 2025; Scholl, 2017). Tailocins are phage tail-derived bacteriocins that lack capsid components and function as autonomous antimicrobial delivery systems. The observed structures showed a sheath diameter of approximately 16.5 nm and an inner tube diameter of 5.3 nm (Fig. S5C), while their lengths varied between extended and contracted states. These dimensions are broadly consistent with those reported for R-type tailocins in *Kosakonia* strains, which typically have outer diameters of 20–21 nm and inner tube diameters of 10–11 nm (Patz et al., 2019). In addition, structures putatively corresponding to F-type tailocins were also observed by cryo-TEM (Fig. S5D, green dashed circle; S5E) (Conners et al., 2023; Gu et al., 2025). Similar to T6SS, tailocins require close-range proximity or direct cell contact for antimicrobial activity, further supporting contact-dependent mechanisms, underlying *M. aeruginosa* suppression.

The larger membrane disruptions observed in *M. aeruginosa* cells likely represent secondary damage zones, where initial puncture events trigger localized phospholipase activity that extends beyond the primary penetration sites (Fridman et al., 2020). Consistent with this interpretation, the coordinated enrichment of T6SS- and tailocin-associated proteins involved in membrane penetration and antimicrobial effector delivery provides molecular evidence for an integrated membrane-targeting antagonistic strategy in *C. rhizoryzae* UM16.

The enrichment of hydrolases, peptidases, and lipases in the UM16 proteome during co-culture suggests that enzymatic degradation of the target cell envelope represents an additional mechanism contributing to *Microcystis* lysis (Fig. S7E and F). Patatin-like phospholipases and phospholipase A-like proteins hydrolyze the acyl ester bonds of glycerophospholipids in cellular membranes, releasing free fatty acids and lysophospholipids that destabilize membrane integrity (Borgo et al., 2022; Hanson et al., 2024). Phospholipase D-like proteins cleave the head groups of glycerophospholipids to generate phosphatidic acid, thereby altering membrane curvature and contributing to membrane disruption (Russell et al., 2013; Zhukovsky et al., 2019). Similarly, the M35, U32, S66, M24, and M28 family peptidases identified in this study are capable of cleaving peptide bonds within peptidoglycan and structural proteins, potentially destabilizing the cell wall of the target organism (Razew et al., 2022). Notably, the co-enrichment of a T6SS-associated phospholipase effector containing a Tle1-like catalytic domain suggests that at least a subset of these lytic enzymes may be directly delivered into *Microcystis* cells through the T6SS apparatus (Wohlfarth et al., 2026). Collectively, these findings indicate that *C. rhizoryzae* UM16 employs a multifaceted enzymatic lytic strategy that operates in concert with T6SS- and tailocin-mediated attack to achieve rapid and efficient suppression of *Microcystis*.

The convergence of evidence from filtrate assays, electron microscopy, and comparative proteomics supports an integrated model of contact-dependent *Microcystis* suppression by *C. rhizoryzae* UM16. In this model, *C. rhizoryzae* UM16 actively locates *M. aeruginosa* cells through chemotactic responses and establishes direct physical contact via surface-associated adhesion mechanisms. Subsequently, antimicrobial effectors are likely delivered through contact-dependent systems, including the T6SS and tailocin-like structures (Fig. 7). These coordinated systems allow for rapid and selective suppression of *Microcystis* while minimizing collateral effects on non-target organisms in the aquatic environment (Fig. 3A).

**Fig. 7.**
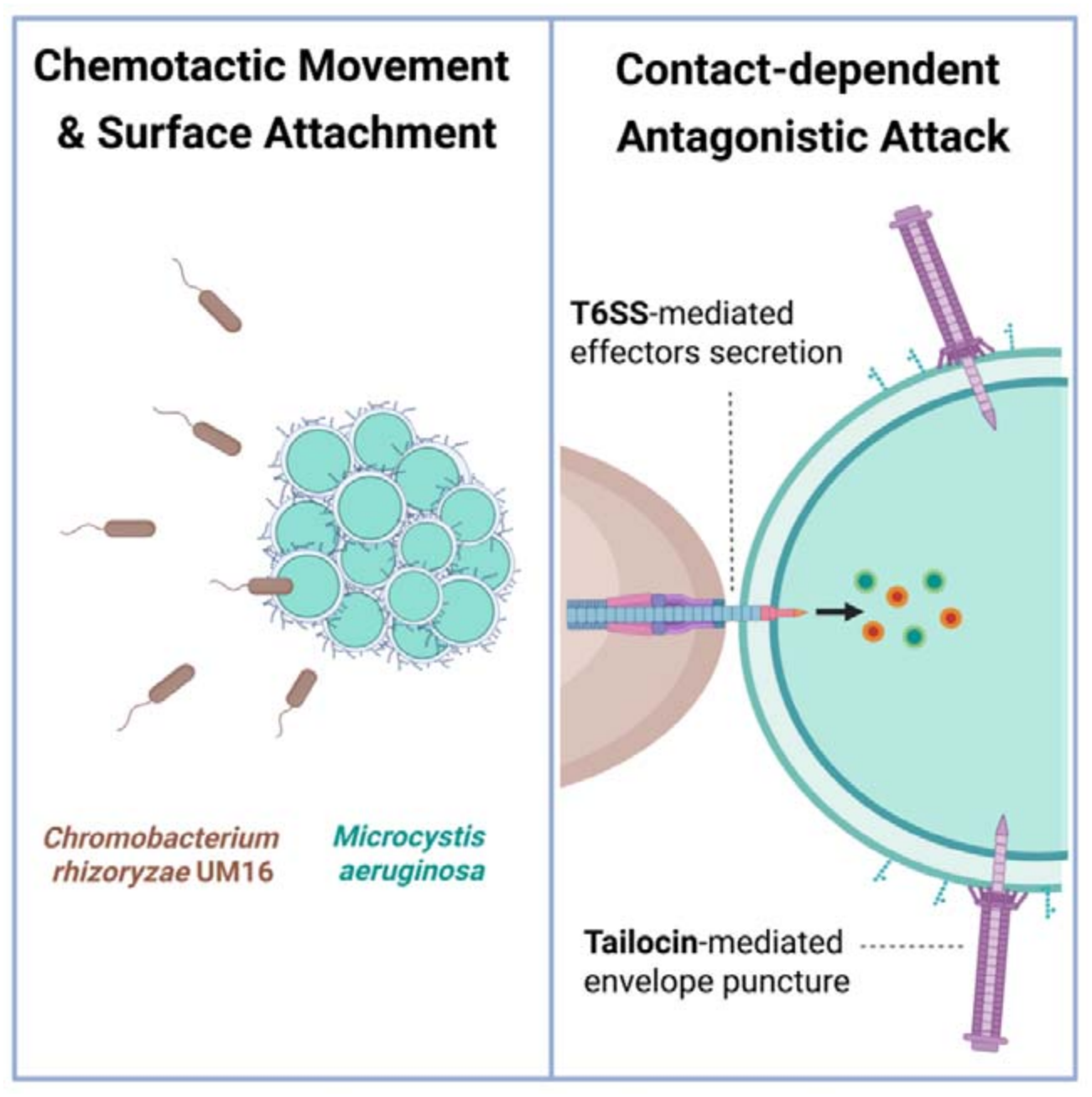
Proposed model of contact-dependent cyanobactericidal activity by *C. rhizoryzae* UM16. **Left**, Chemotactic movement & Surface attachment: Upon sensing *M*. *aeruginosa*, *C*. *rhizoryzae* UM16 undergoes directed chemotactic movement toward *Microcystis* cells and subsequently attaches to its surface. **Right**, Contact-dependent antagonistic attack: Following surface attachment, *C. rhizoryzae* UM16 deploys two distinct contact-dependent killing mechanisms: (1) Type VI Secretion System (T6SS), which mediates direct effector protein delivery into *M. aeruginosa* cells, and (2) tailocin-mediated envelope puncture.

### 4.3. Mechanistic basis of M. aeruginosa cell death

Structural and proteomic evidence indicate that *M. aeruginosa* cell death during interaction with *C. rhizoryzae* UM16 is associated with localized, contact-mediated membrane disruption. Cryo-TEM revealed disrupted cellular remnants containing gas vesicles and other intracellular structures characteristic of cyanobacteria (Fig. 2E), indicating severe loss of cellular integrity (Aguilera et al., 2021). The enrichment of abortive infection (Abi)-related proteins further suggests the activation of stress-associated defense responses in *M. aeruginosa* upon contact with *C. rhizoryzae* UM16 (Fig. 5E). Abi systems are typically associated with altruistic cellular responses that limit the spread of infection through premature cell death (Lopatina et al., 2020; Zou et al., 2025). Although Abi systems are classically associated with bacteriophage defense, their enrichment in this study may reflect a generalized stress response to phage tail-like membrane damage induced by tailocin-mediated attack. Moreover, the sustained high abundance of HlyD, together with the marked enrichment of Hly at 2 h, suggest that *M. aeruginosa* activates defensive or counteractive responses against *C. rhizoryzae* UM16 (Wang et al., 2026), although these responses did not appear to be ultimately effective.

Proteomic profiling during co-culture revealed broad reductions in the abundance of photosynthesis-associated proteins in *M. aeruginosa*, with key components of both Photosystem I (PSI) and Photosystem II (PSII) among the most strongly downregulated proteins (Fig. 6). Specifically, core reaction center subunits of PSI (PsaA, subunits IV, and XII) and PSII (D2, Psb28, manganese-stabilizing polypeptide, oxygen evolving complex protein PsbP, and the 44 kDa subunit), as well as assembly proteins (Ycf3 and Ycf4), were consistently downregulated, indicating progressive dismantling of the photosynthetic apparatus (Bai et al., 2021; Nellaepalli et al., 2018; Shevela et al., 2023). In contrast, a limited subset of PSI and PSII structural subunits (PsaB, PsaC, PsbQ, Psb27, CP47, and PSII extrinsic protein) exhibited increased abundance. This suggests that *Microcystis* initially attempts to compensate for photosynthetic damage through stress-induced repair responses (Chen et al., 2022; Komenda et al., 2024; Li et al., 2022). However, the concurrent and widespread reduction of core reaction center components indicates that these compensatory efforts were ultimately insufficient to prevent the rapid collapse of photosynthetic function.

This molecular-level disruption of the photosynthetic machinery was further supported by a dramatic decline in active chlorophyll levels in co-culture samples (Fig. S1C). Active chlorophyll decreased to an average of 37 μg/L at 1 h post-inoculation, compared with an average of 223 μg/L in the *Microcystis* control group. These findings indicate that *C. rhizoryzae* UM16-mediated killing rapidly and irreversibly compromises the photosynthetic capacity of *M. aeruginosa*. Furthermore, broad reductions in stress- and defense-associated proteins (Fig. S8) suggest that *M. aeruginosa* cells were ultimately unable to mount an effective stress response following contact with *C. rhizoryzae* UM16. Collectively, the structural evidence of membrane disruption, the rapid depletion of photosynthetic proteins, and the concurrent decline in active chlorophyll support a contact-dependent mode of killing, in which direct physical interaction with *C. rhizoryzae* UM16 drives rapid and irreversible disruption of core cellular functions in *Microcystis* (Allsopp and Bernal, 2023; Russell et al., 2013).

### 4.4. Ecological significance and biocontrol potential

The contact-dependent antagonistic activity of *C. rhizoryzae* UM16 against *M. aeruginosa* suggests both ecological relevance and potential applicability as a biological control agent in freshwater systems. The involvement of tailocin-mediated attack may confer intrinsic target specificity, as tailocins recognize defined cell surface structures such as lipopolysaccharide (LPS) O-antigen components (Backman et al., 2024; Heiman et al., 2022). Consequently, bacterial and eukaryotic organisms lacking *Microcystis*-like surface architectures would be expected to exhibit limited susceptibility to this mode of attack, suggesting a relatively low likelihood of direct adverse effects on non-target freshwater organisms (Fig. 3A).

Nevertheless, susceptibility among non-target bacterial taxa cannot be fully excluded, particularly among closely related microorganisms that may share similar surface LPS structures. However, any such non-target effects would likely be restricted to a narrow subset of the microbial community. Importantly, tailocins differ fundamentally from bacteriophages in that they are capsid-less, non-replicative particles (Ibarguren et al., 2025), thereby eliminating risks associated with viral propagation, horizontal transmission, or long-term environmental persistence. Because tailocin release is typically coupled to producer cell lysis, their accumulation and prolonged residual effects in the environment are strictly limited.

The ecological context of *C. rhizoryzae* UM16 further supports its potential suitability for biocontrol applications. *C. rhizoryzae* UM16 was originally isolated as a symbiotic bacterium from a submerged freshwater plant, indicating its natural adaptation to freshwater ecosystems (Gao et al., 2026). This origin suggests pre-existing integration within aquatic microbial community networks (Meyer et al., 2017). Unlike chemical algicides or non-native biological agents, UM16 represents an autochthonous member of the freshwater microbiota, reducing the risk of introducing foreign organisms or synthetic compounds into the ecosystem (Coyne et al., 2022; Morón-López et al., 2024). Such ecological compatibility may minimize the threat of unintended environmental disturbance and facilitate more stable integration into natural microbial community dynamics.

Despite these favorable attributes, the introduction or enrichment of a contact-dependent antagonist such as *C. rhizoryzae* UM16 may influence microbial community composition through indirect ecological effects. A rapid decline in *M. aeruginosa* abundance could lead to secondary restructuring of microbial assemblages, nutrient fluxes, and trophic interactions. Therefore, the broader ecological consequences of *C. rhizoryzae* UM16 deployment, including its indirect effects on microbial community structure and nutrient dynamics, require further investigation through community-scale analyses and long-term field monitoring. Future studies should also clarify the relative contributions of T6SS- and tailocin-mediated mechanisms to cyanobactericidal activity and evaluate the stability, ecological safety, and efficacy of UM16-based interventions under diverse environmental conditions.

## Conclusions

This study demonstrated that *Chromobacterium rhizoryzae* UM16 suppresses *Microcystis aeruginosa* through contact-dependent mechanisms involving chemotactic targeting, physical attachment, and membrane-disrupting effectors, including T6SS, tailocins, and lytic enzymes. The integration of cryo-TEM imaging and comparative proteomics revealed coordinated structural and molecular responses during bacterial-cyanobacterial interactions, providing mechanistic insight into direct contact-mediated antagonism. The target specificity potentially associated with tailocin-mediated recognition of *M. aeruginosa* surface structures, together with the origin of *C. rhizoryzae* UM16 as a native freshwater symbiotic bacterium, suggests its potential for selective and ecologically compatible biocontrol applications. These findings establish a foundation for the development of contact-dependent bacterial agents as targeted interventions against cyanobacterial blooms. Further investigation of *C. rhizoryzae* UM16 and symbiotic bacteria associated with submerged macrophytes may uncover additional mechanisms underlying macrophyte-mediated bloom suppression and broaden the repertoire of candidates available for sustainable bloom management.

## CRediT authorship contribution statement

**Seonah Jeong:** Conceptualization, Writing – original draft, Methodology, Investigation, Formal analysis, Data curation, Visualization. **Ga Seul Lee:** Writing – original draft, Formal analysis, Investigation, Methodology. **So-Ra Ko:** Investigation, Formal analysis, Resources. **Hayoung Lee:** Investigation, Formal analysis. **Minjae Son:** Investigation, Formal analysis. **Yun-Kyoung Kwon:** Investigation. **Jeong Hee Moon:** Methodology, Supervision, Project administration. **Hee-Sik Kim:** Supervision, Project administration, Funding acquisition. **Chi-Yong Ahn:** Conceptualization, Supervision, Writing – review & editing, Methodology, Project administration, Funding acquisition.

## Acknowledgements

We are grateful to Zhun Li for valuable advice regarding the cryo-TEM analysis. We also thank Sunggyu Lee and Yeon Su Son from KARA, KAIST for their kind assistance. We are grateful to our colleagues for their interest in this study and for valuable discussions.

## Declaration of generative AI use

During the preparation of this work, the authors used ChatGPT (OpenAI) only for English language editing and improvement of readability. After using this tool, the authors reviewed and edited the content as needed and take full responsibility for the content of the published article.

## Data availability

The proteome data generated from current study are available via ProteomeXchange with identifier PXD079811.

