## supplementary for "Contact-dependent cyanobactericidal activity of *Chromobacterium rhizoryzae* UM16 against *Microcystis aeruginosa* revealed by comparative proteomics and electron microscopy"

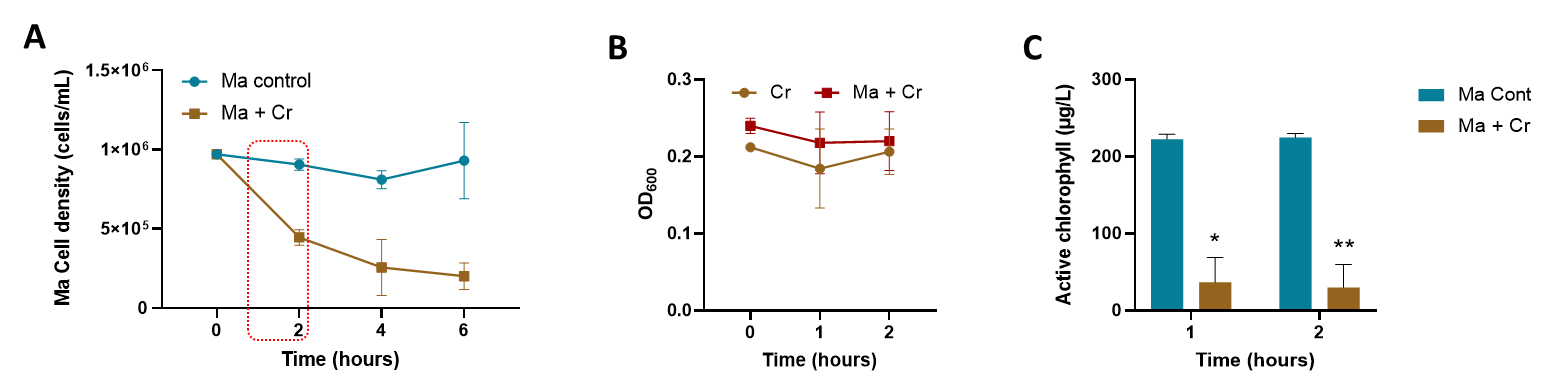

**Fig. S1.** **A**, changes in *Microcystis aeruginosa* (Ma) cell density over time to determine optimal harvesting time for proteomic analysis of *Chromobacterium rhizoryzae* UM16 (Cr) and *M. aeruginosa* during co-culture assay. Cell density was monitored at 2-h intervals to identify the time point where *Microcystis* cells showed significant lysis while retaining sufficient biomass for proteomic analysis. **B**, bacterial viability in BG11 medium was confirmed by monitoring OD_600_ of Cr. Cells were harvested at 1 h and 2 h post-inoculation. **C**, comparison of active chlorophyll levels (μg/L) at 1 h and 2 h after Cr treatment. **p* < 0.05, ***p* < 0.01 (vs. Ma control). Error bars represent standard deviation (SD).

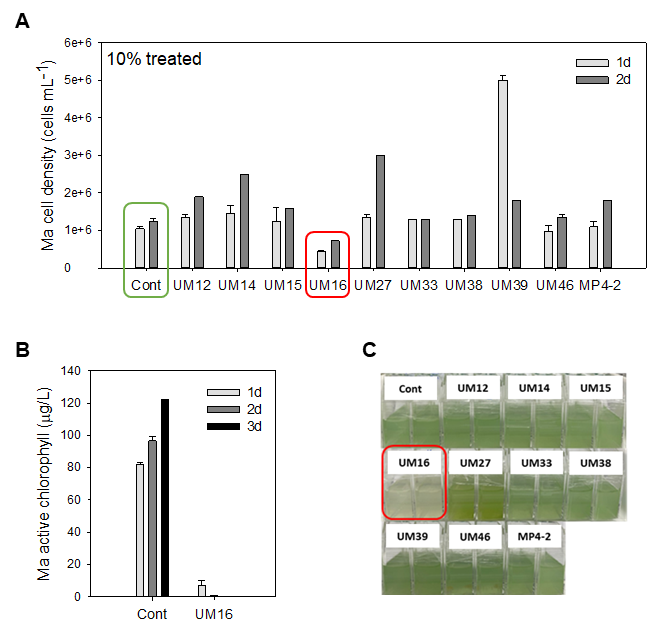

**Fig. S2.** Secondary cyanobactericidal screening results. **A**, quantitative cyanobactericidal activity comparison across 10 bacterial strains. UM16, showing the strongest algicidal activity, is highlighted in red box, while the green box indicates the controls. **B**, chlorophyll measurements showing sustained algicidal activity of UM16 over 3 days (means ± SD). **C**, secondary screening after 2 days of flask co-culture showing differential growth inhibition. Red box highlights suppressed cultures with UM16.

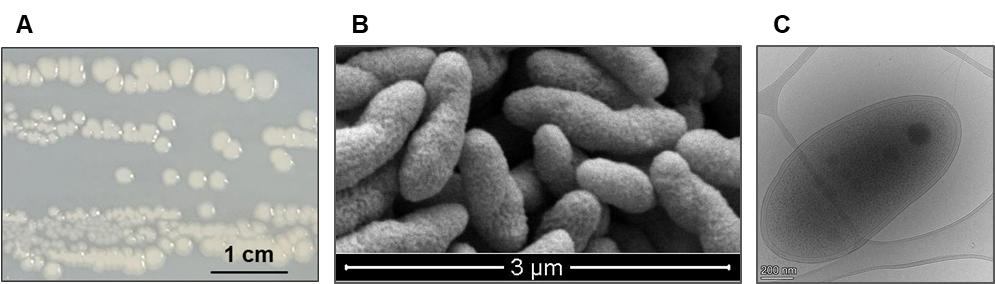

**Fig. S3.** Colony morphology (**A**), scanning electron microscopy (SEM) image (**B**), and cryo-transmission electron microscopy (cryo-TEM) image (**C**) of *Chromobacterium rhizoryzae* UM16.

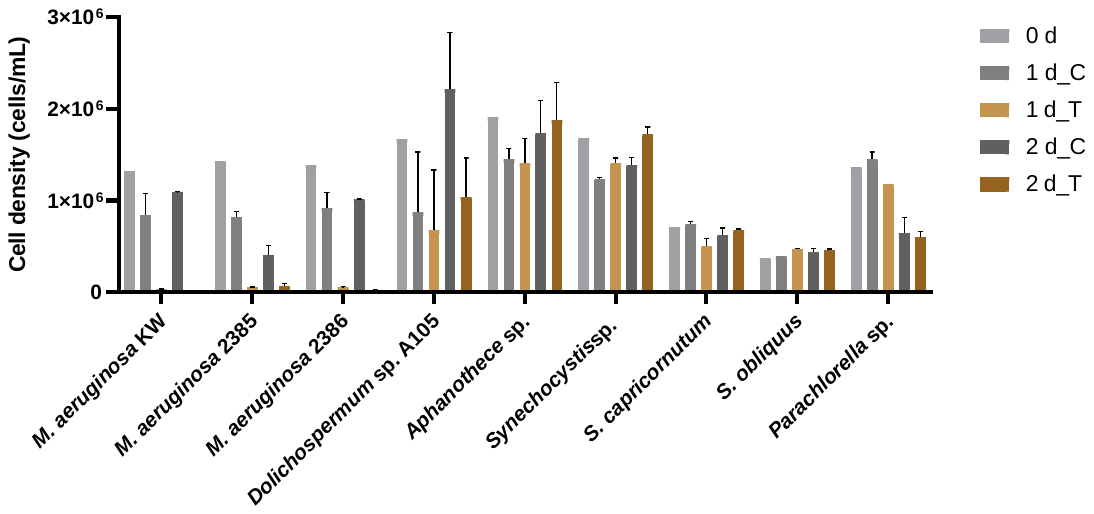

**Fig. S4.** Cell densities of 9 different algal strains co-cultured with *Chromobacterium rhizoryzae* UM16 over 2 days (means ± SD).

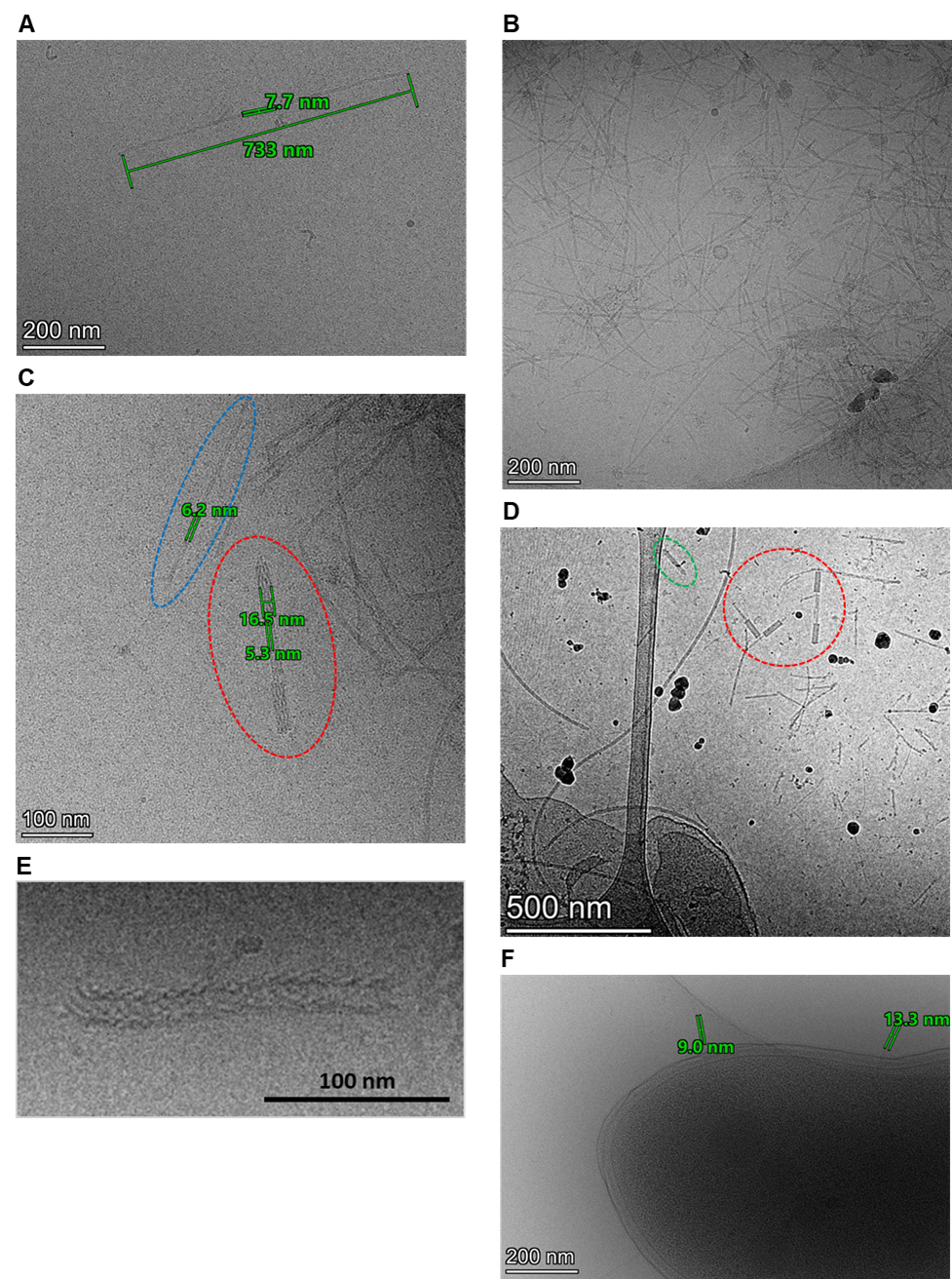

**Fig. S5.** Cryo-TEM images of *C. rhizoryzae* UM16 showing ultrastructural features during co-culture with *M. aeruginosa*: **A**, type VI secretion system (T6SS)-like structure with size measurements; **B**, abundant T6SS-like structures, cellular remnants, and extracellular vesicles following *M. aeruginosa* lysis; **C**, T6SS-like structure (blue dashed circle) and two R-type tailocin-like structures (red dashed circle) with size measurements; **D**, two types of tailocin-like structures, with green dashed circle indicating the F-type, and red dashed circle indicating the R-type; **E**, F-type tailocin-like structure; **F**, pilus-like structures with size measurements.

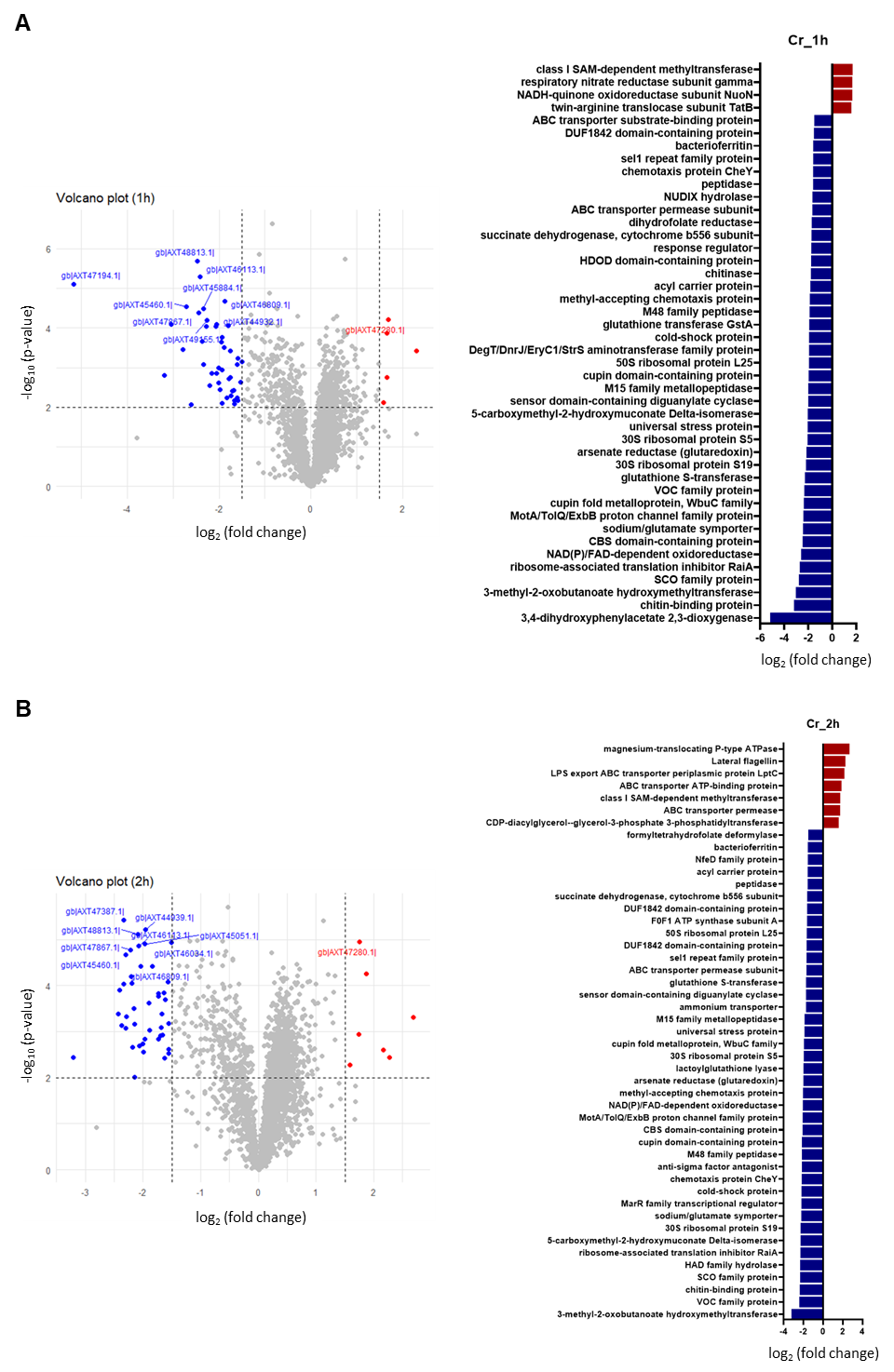

**Fig. S6.** Volcano plots showing proteomic changes in *C. rhizoryzae* UM16 during interaction with *M. aeruginosa* KW at 1 h (A) and 2 h (B). The x-axis indicates log_2_ fold change with a threshold of ± 1.5, and the y-axis indicates -log_10_ *p*-value with a threshold of 2 (corresponding to *p* = 0.01). The list of proteins is presented along with their annotated functions.

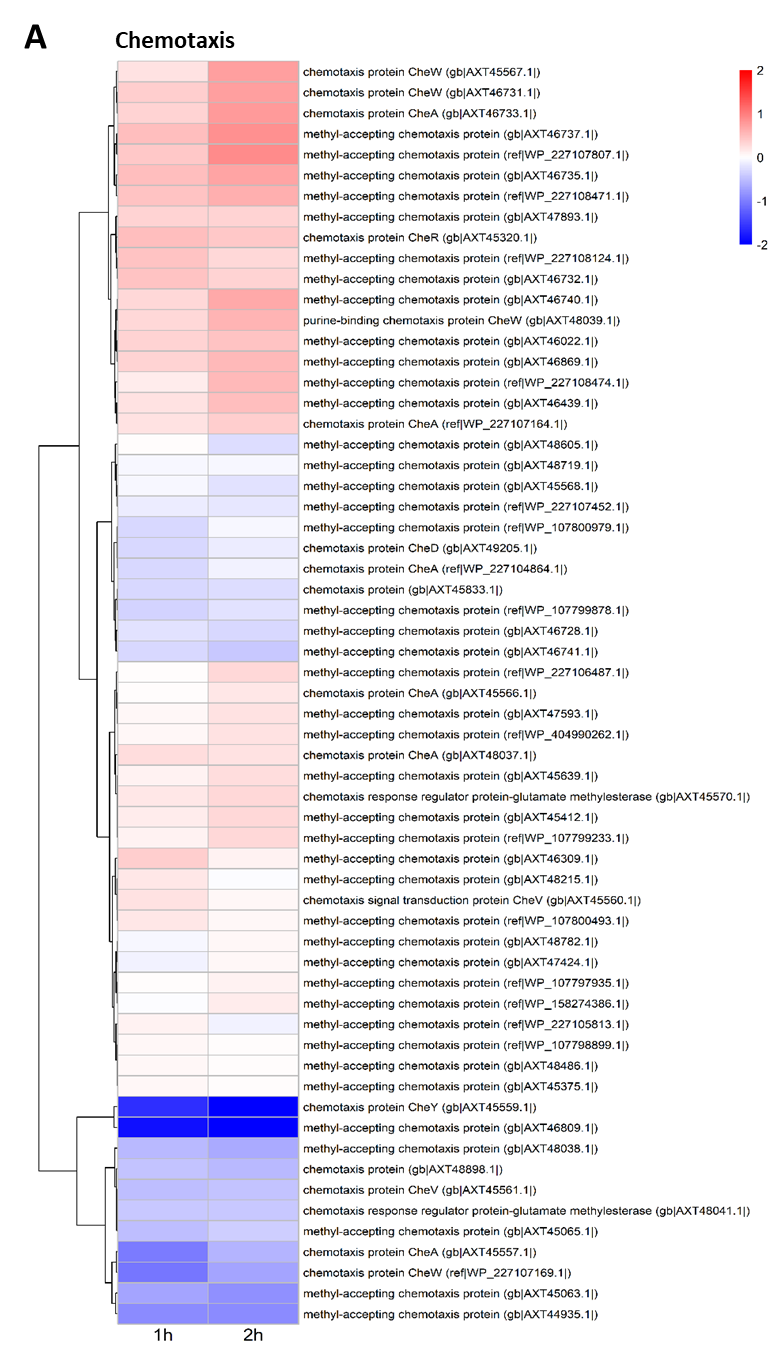

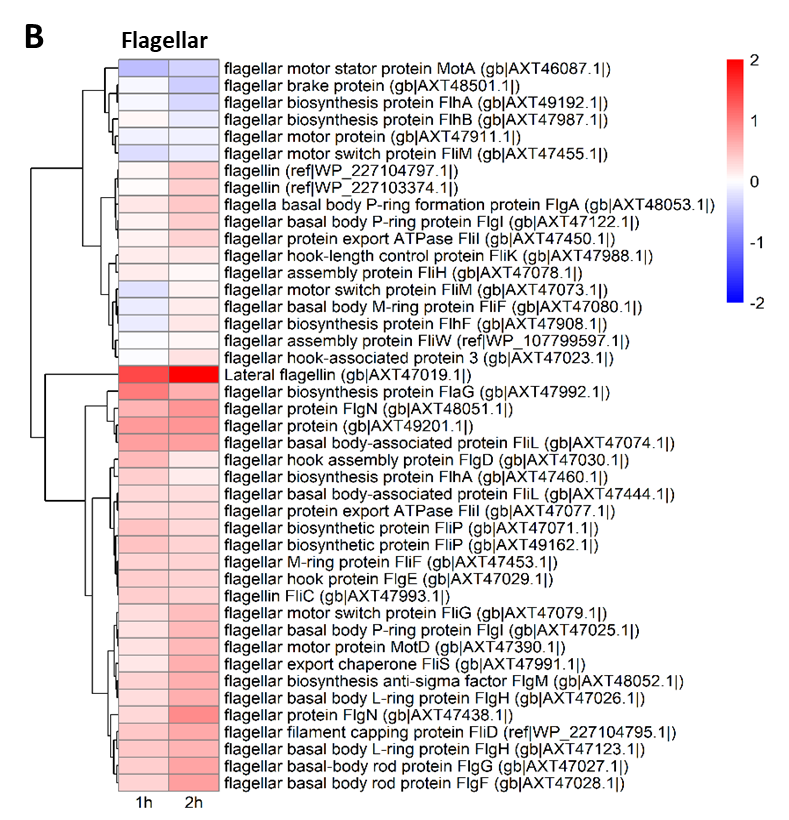

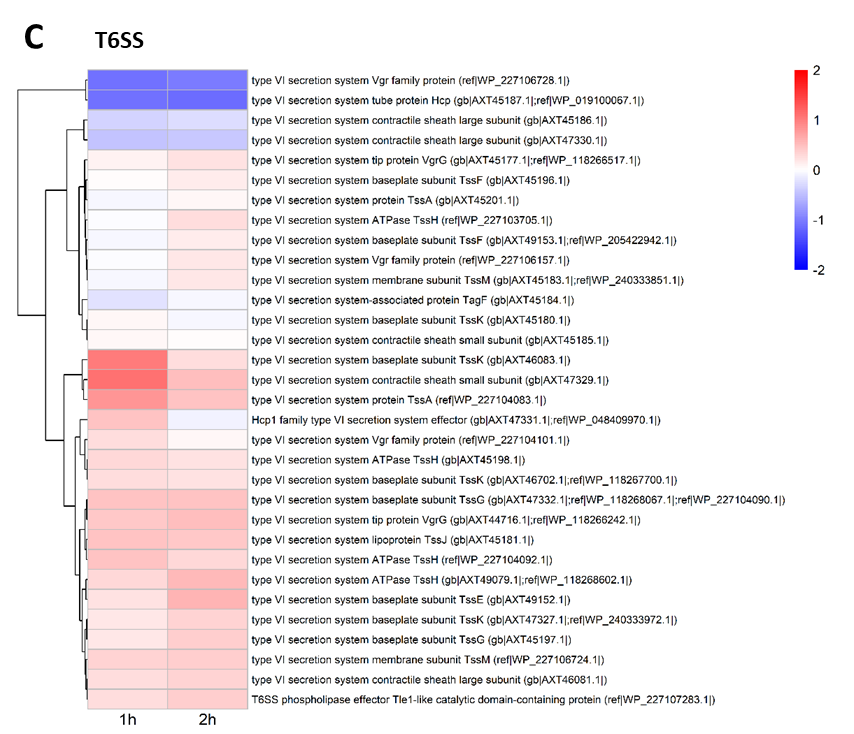

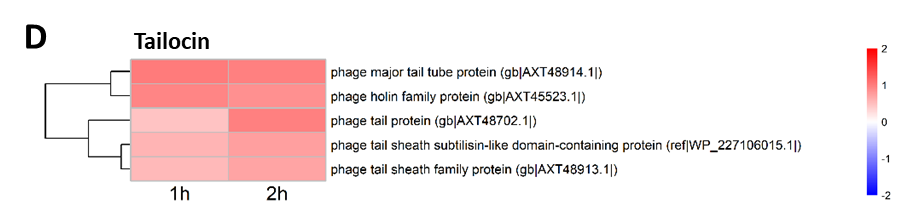

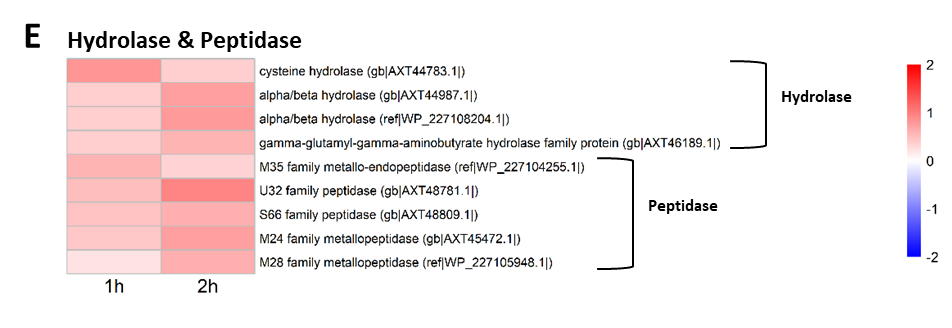

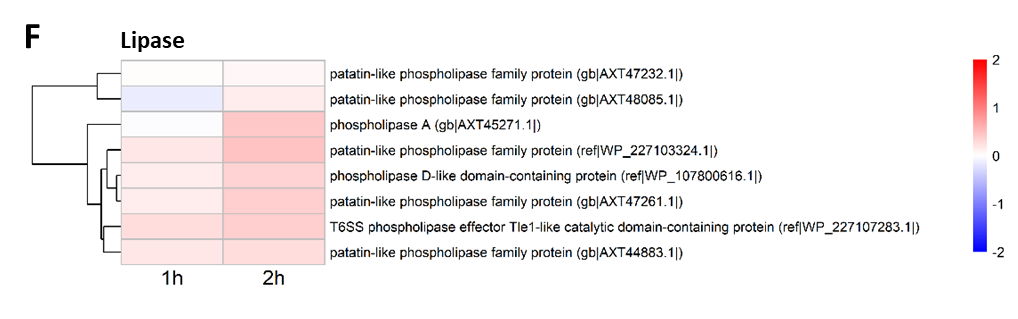

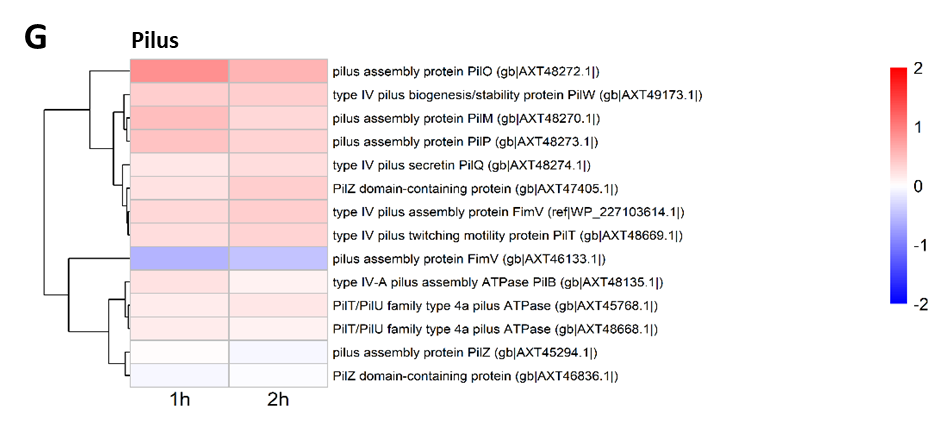

**Fig. S7.** Global expression patterns of key protein systems in *C. rhizoryzae* UM16 during interaction with *M. aeruginosa* KW. Heatmaps display protein abundance changes (log₂ fold change) at 1 h and 2 h for: **A**, chemotaxis components; **B**, flagellum; **C**, T6SS; **D**, tailocin; **E**, hydrolase and peptidase; **F**, lipase; **G**, pilus components. Hierarchical clustering indicates co-regulated expression within functional groups. Color scale represents log₂ fold change.

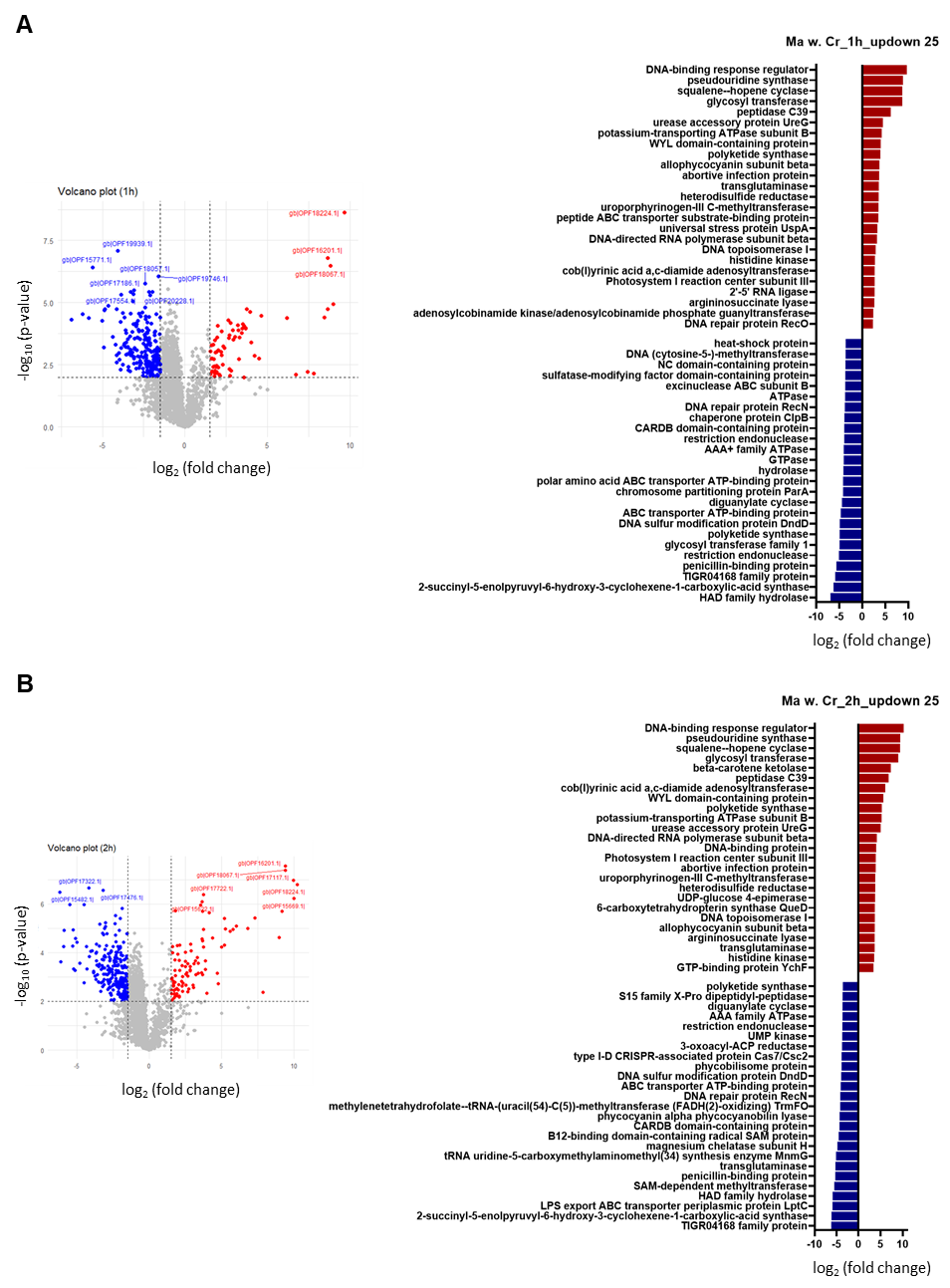

**Fig. S8.** Volcano plots showing proteomic changes in *M. aeruginosa* KW during interaction with *C. rhizoryzae* UM16 at 1 h (A) and 2 h (B). The x-axis indicates log_2_ fold change with a threshold of ± 1.5, and the y-axis indicates -log_10_ *p*-value with a threshold of 2 (corresponding to *p* = 0.01). The top 25 proteins showing the most significant changes are presented along with their annotated functions.
